# The minimum inhibitory dose (MID): a dynamic alternative to the minimum inhibitory concentration (MIC) for guiding antibiotic treatment

**DOI:** 10.64898/2026.12.03.771163

**Authors:** Leah Childers, Sören Abel, Bente Børud, Pia Abel zur Wiesch, Jessica M. Conway

**Affiliations:** Department of Mathematics, Pennsylvania State University, University Park, PA 16802, USA; Department of Bacteriology, Norwegian Institute of Public Health, Oslo, Norway; Department of Pharmacy, UiT The Arctic University of Norway, Tromsø, Norway

**Author notes:** P.A.z.W. contributed equally to this work with J.M.C.

**Keywords:** Antibiotic resistance, PK/PD, Antibiotic therapy, Antibiotic efficacy, Floquet theory

## Abstract

Rising antimicrobial resistance is a global public health crisis. It is essential to develop antibiotic dosing strategies that maximize efficacy while minimizing unnecessary drug exposure, which can accelerate the emergence of resistance. Antibiotic susceptibility testing primarily relies on minimum inhibitory concentrations (MICs), a single value summarizing susceptibility, measured at static concentrations. However, designing clinical dosing strategies based on MICs poses significant challenges, also because antibiotic concentrations fluctuate with repeated dosing. To address this gap, we introduce the minimum inhibitory dose (MID), a dynamic analog of the MIC, calculated from accessible experimental data, dosing intervals, and antibiotic half-lives. The MID describes a dose threshold above which bacterial populations show net decline from one dose to the next. This single value captures effects that the MIC cannot reflect, including fitness costs of resistance and fluctuating drug concentrations. We calculate the MID using Floquet theory to analyze a mathematical model that couples bacterial growth with antibiotic pharmacokinetics/pharmacodynamics. We show how this MID framework recapitulates recommendations across distinct antibiotic classes for *Escherichia coli*: minimizing the total daily dose using the MID recovers frequent low dosing for time-dependent antibiotics (e.g., ampicillin) and infrequent high dosing for concentration-dependent antibiotics (e.g., rifampin). Finally, we apply this framework to *N. gonorrhoeae* treated with ceftriaxone and show that MID trends mirror the historical dose-size adjustments driven by rising resistance.

## Introduction

Antibiotics have revolutionized medicine, saving millions of lives from previously fatal bacterial infections [1]. However, the rise of antimicrobial resistance (AMR) threatens to erode advances [1]. Resistant infections are difficult to treat, narrowing effective treatment options [1, 2]. *Neisseria gonorrhoeae* treatment offers a striking example: WHO’s Enhanced Gonococcal Antimicrobial Surveillance Programme (EGASP) report shows that between 2022 and 2024, resistance to ceftriaxone, the antibiotic currently recommended for first-line treatment, rose from 0.8% to 5% among participating sentinel countries [3].

Both unnecessary antibiotic use and sub-optimal dosing regimens can favor the selection of resistant bacteria and thereby drive the rise in AMR [4, 5]. Optimizing therapy means identifying dosing regimens that achieve sufficient antibacterial activity as drug concentrations change over time, which requires understanding both pharmacokinetics (PK), which describes how drug concentrations change over time in the body, and pharmacodynamics (PD), which relates drug concentrations to their biological effects [6].

PK reflects drug absorption, distribution, metabolism, and excretion, which determine drug concentrations over time, including at infection sites [6]. PK profiles are commonly characterized by key metrics such as the elimination half-life (*τ*_half_), the area under the concentration–time curve (AUC), a measure of cumulative exposure, and the maximum drug concentration (*C*_max_) [6].

PD is commonly characterized by parameters such as the maximum drug effect (*E*_max_) and the concentration producing 50% of that effect (*EC*_50_) [7]. For antibiotics, a particularly relevant response is the change in net bacterial growth rate *ψ*. However, bacterial susceptibility is commonly characterized using the minimum inhibitory concentration (MIC), the lowest concentration that prevents visible growth under standardized *in vitro* conditions [8].

The complete concentration–response curve describes how the net bacterial growth rate varies with antibiotic concentration [7]. Often represented by a sigmoidal Hill function [7], it is characterized by parameters describing bacterial growth in the absence of antibiotics, maximal killing at high concentrations, and the steepness of the response; these parameters are estimated from time-kill experiments conducted across a range of antibiotic concentrations [7]. The MIC is a single point on this curve, the concentration at which net growth is zero (Fig. 1). Changes in antibiotic susceptibility may be accompanied by alterations in any of these parameters, for example, lower growth from fitness costs or slower killing in tolerant strains, with consequences for dosing that cannot be inferred from a shift of the MIC alone.

**Fig. 1.**
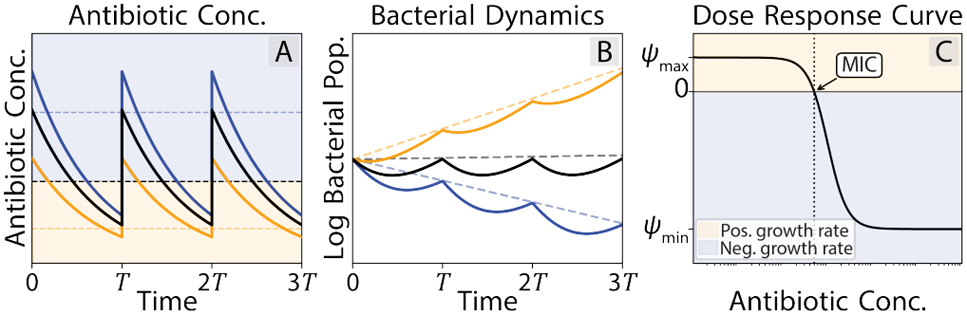
Illustration of PK/PD functions and bacterial concentrations under constant vs. periodic antibiotic dosing. (A) Three periodic antibiotic schedules with the same period *T*; (B) corresponding bacterial dynamics. Dotted lines for (A,B) show analogous constant concentration regimens and bacterial dynamics. (C) Antibiotic dose-response curve.

Translating these concentration–response relationships into dosing recommendations additionally requires accounting for changing drug exposure. While susceptibility is typically measured at constant antibiotic concentrations, drug concentrations fluctuate over time *in vivo* (Fig. 1A). Antibiotic efficacy is therefore commonly characterized by one of three PK/PD indices [9]: the ratio of peak concentration to MIC (*C*_max_/MIC), the ratio of the area under the concentration–time curve to MIC (AUC/MIC), and the fraction of the dosing interval during which concentrations remain above the MIC (%*T*_>MIC_). *C*_max_/MIC and %*T*_>MIC_ are typically associated with concentration-dependent killing (e.g., aminoglycosides [9]) and time-dependent killing (e.g., *β*-lactams such as ceftriaxone and ampicillin [10]), respectively. In contrast, AUC/MIC captures cumulative exposure and predicts efficacy across both patterns (e.g., fluoroquinolones and vancomycin [9]). Which index applies, and its target, is identified empirically in dose-fractionation experiments; a drug can even follow different indices for different endpoints, as rifampin does for killing (AUC/MIC) and resistance suppression (*C*_max_/MIC) [11]. PD models instead combine the drug concentration time course with the bacterial concentration–response relationship [12]. An analytical inhibition threshold can further reveal how individual or combined changes in PD parameters affect dosing requirements, without repeatedly simulating bacterial trajectories or first selecting a dominant PK/PD index.

Here, we introduce the **Minimum Inhibitory Dose (MID)** as a dynamic analog to the MIC and aim to unify these frameworks into a single, simple, interpretable dose threshold. We define it as the smallest repeated dose of a drug that prevents the *net* growth of the target microorganism over the interval between successive doses (Fig. 1A,B).

Concretely, we consider a dose *A*_0_ administered every *T* hours or days after concentrations have reached periodic steady state. Bacterial killing and regrowth can offset one another within each interval (Fig. 1B); the MID marks their no-net-growth boundary. Unlike the MIC, it depends on both the PK/PD parameters and the dosing interval. Comparing MID values at a common interval and exposure scenario quantifies the relative change in dose required for inhibition. The absolute dose can then be compared with practical dosing limits. This makes it easier to assess whether a regimen change can accommodate reduced susceptibility, particularly when alternative antibiotics are limited.

We calculate and demonstrate the MID using an unbounded bacterial growth model. Floquet theory links the dynamics within one periodic dosing interval to growth or decline across successive intervals, yielding an inhibition criterion without simulating the full treatment trajectory. The criterion itself holds for any periodic linear growth model; the closed form here follows from the chosen PK/PD functions. The MID brings together concentration, time, bacterial susceptibility, and tissue exposure at the regimen level. We demonstrate the unifying nature of the MID framework by recovering known dosing schedules for ampicillin, a time-dependent antibiotic, and rifampin, a concentration-dependent antibiotic. We close with ceftriaxone treatment of *N. gonorrhoeae*, where rising MICs have already prompted dose increases [13] and the question is whether an established antibiotic can be retained by adapting the regimen.

## Methods

To compute the MID in our linear bacterial growth model, we use Floquet theory, which permits analysis of linear ODE systems with periodic coefficients (SI Appendix D.1). Periodicity arises from the antibiotic concentration profile *A* (*t*) under regular dosing. Floquet theory lets us quantify how much bacteria grow or decay from one dosing interval to the next via the Floquet multiplier *μ* = (bacterial population *b* (*T*) at the end of one period *T*)/(bacterial population *b* (0) at the start of the interval). *μ* describes the growth/decay behavior; if *μ* > 1, the population grows from period to period by 100( *μ* − 1)%; if *μ* < 1, the population decays by 100(1 − *μ*)% each period.

The Floquet multiplier provides a generalization of the MID. For any *μ* ∈ (0, 1], we define MID^( *μ*)^ as the dose necessary to achieve a period-to-period bacterial population reduction of a factor of *μ* each period. For example, the MID^(0.1)^ is the dose that yields a 90% reduction each period. The MID corresponds to MID^(1)^, so the bacterial population dynamic is periodic, exhibiting no net growth or decay – it does not globally grow or shrink over time. Dosing above MID yields *μ* < 1, guaranteeing bacterial decay. Focusing on net growth permits us to investigate practical dosing challenges, such as dosing to achieve period-to-period stasis (MID), dose size to achieve a desired net growth rate over time, or dose size to achieve some net reduction after *N* doses.

Throughout this work, we compute *μ* as a function of the dose size *A*_0_ and model parameters, and then determine the value of *A*_0_ that gives a desired *μ*. For the models we consider, we derive *μ* analytically (SI Appendix D.1). In the following, we present simple PK, PD, and bacterial growth models, then derive our MID from them. In the Results, we illustrate applications of the MID and its generalization.

### PK, PD, and Bacterial Growth Rate Models

The standard exponential growth rate model of bacterial growth under antibiotic treatment is given by

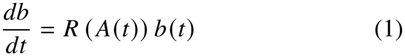

where *b* is the bacterial population, *R* is the dose-response curve as a function of antibiotic concentration (PD model), and *A* is the antibiotic concentration as a function of time *t* (PK model). Since this is a linear system, we can apply Floquet theory directly. We use an *E*_max_ dose-response curve to model the PD, i.e., the reduction in net bacterial growth rate due to the antibiotic. We will illustrate our results with the parametrization from Regoes et al. (2004) [7] since it directly incorporates the MIC, allowing us to relate the MID to the MIC (SI Appendix B):

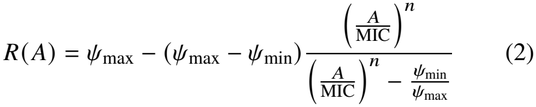

(Fig. 1C), for *ψ*_max_, the maximum growth rate of the bacteria in the absence of antibiotics; *ψ*_min_, the minimum growth rate of the bacteria at high antibiotic concentrations; MIC, the minimum inhibitory concentration; and *n*, the Hill coefficient, a unitless parameter that determines the steepness of the dose-response curve.

We consider an antibiotic dosing regimen in which a dose of size *A*_0_ is given every *T* units of time. We assume the antibiotic distributes instantaneously and decays exponentially with rate *α*, and permit accumulation. We also assume we are in the steady-state regime, so our antibiotic concentration function is periodic and given by

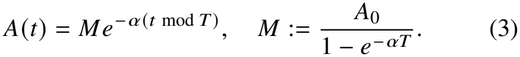

(derived in SI Appendix C). Fig. 1A shows *A*(*t*) = *A*_0_*e*^−*α*(*t* mod *T*)^ with no accumulation for illustration; however, due to accumulation, *A*_0_ < the steady-state peak concentration *M*. For clarity, when we refer to the MID, we mean *A*_0_, not *M*, because, in practice, the dose size *A*_0_ is the quantity we can control.

### Calculating the MID for the Standard Growth Rate Model

From Eq. (1), we can derive an analytic expression for the Floquet multiplier *μ* as a function of *A*_0_, which in turn will allow us to identify the value of *A*_0_ that gives *μ* = 1, the MID (detailed derivation in SI Appendix D.2.2).

Substituting the dose response curve *R* (*A*) (Eq. (2)) and the periodic antibiotic concentration function *A* (*t*) (Eq. (3)) into the bacterial growth rate model (Eq. (1)) yields a linear ODE with periodic coefficients. Applying Floquet theory (SI Appendix D.1), we calculate the Floquet multiplier 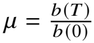 by integrating the net growth rate over one period. *A*_0_ yielding *μ* = 1 gives the MID:

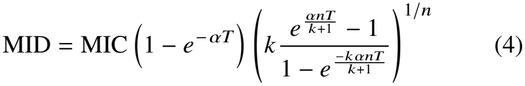

where 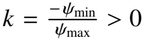.

The MID requires *k* > 0, i.e., *ψ*_min_ < 0, since Eq. (4) is obtained from the *E*_max_ form via 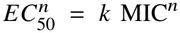 (SI Appendix B), which has no positive solution for *EC*_50_ unless *k* > 0. Equivalently, bacterial elimination can occur only if the drug’s maximum effect exceeds the bacteria’s natural growth rate (*ψ*_min_ < 0), consistent with intuition.

We can also use Eq. (4) directly to gain insight into dosing strategies. Since the MID is an increasing function of *T* (SI Appendix E.1), it would appear that minimizing *A*_0_, for example to avoid toxicity thresholds, can be achieved by minimizing the dosing interval *T*. However, shorter intervals increase drug accumulation, so the peak concentration *M* > *A*_0_ may still exceed the toxicity threshold, and a very small *T* may not be practical.

A more informative quantity to minimize is the rate of antibiotic use, i.e., the dose administered per unit time, which is proportional to 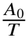. The *T* that minimizes 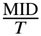 yields a dosing interval that ensures bacterial decay while minimizing antibiotic exposure per unit time. Since MID / *T* is also proportional to the standard AUC metric, this provides a direct connection between the MID framework and classical PK optimization. Next, we explore the behavior of MID / *T* for empirically parameterized antibiotics to show how this framework can recover general dosing strategies.

## Results

The MID expression given by Eq. (4) permits investigation of the MID as a function of the model’s other PK and PD parameters (SI Appendix E.3).

The most influential parameters in MID are MIC, growth rate ratio *k* = −*ψ*_min_ / *ψ*_max_, Hill coefficient *n*, antibiotic half-life *τ*_half_ = ln (2) / *α*, and dosing interval *T* (SI Appendix A.1). While the MID is directly proportional to the MIC, a resistance mutation that increases the MIC raises the MID by exactly the same factor only if all other parameters are unchanged. Fitness costs and antibiotic tolerance do not always influence the MIC, but may affect dosing requirements. For example, the MID decreases when the maximal growth rate decreases due to fitness costs and increases when antibiotic tolerance decreases the maximal kill rate. The dosing interval would remain unadjusted, as the MIC does not change the optimal dosing interval *T* that minimizes MID / *T*, the antibiotic exposure per unit time. Conversely, the MID depends nonlinearly on other PK and PD parameters; for example, a shorter half-life predicts a smaller optimal *T* because the antibiotic concentration decays faster.

Next, we show examples of MID/ *T* using *in vitro* parameter values [7] to illustrate how the MID framework recovers known dosing schedules for distinct antibiotic classes. We use ampicillin and rifampin, respectively categorized as time-dependent and concentration-dependent antibiotics, to illustrate how the MID unifies categories. We then discuss the relationship between the MIC and the MID using a contemporary clinical example, ceftriaxone (CRO) against *N. gonorrhoeae* (NG), to demonstrate the framework’s potential utility in assessing dosing in the presence of resistance.

### The MID for Frequently and Infrequently Dosed Antibiotics

Dosing schedules are crucial to treatment success. In the simplest possible model, only the time above the MIC matters. We first use this very simplified example, in which bacteria grow at *ψ*_max_ below the MIC and are killed at *ψ*_min_ above it, with an abrupt rather than a gradual transition between growth and death (a step function; SI Appendix G). If *f* is the fraction of the dosing interval spent above the MIC, stasis requires (1 − *f*) *ψ*_max_ + *f ψ*_min_ = 0, so the critical fraction is *f* ^∗^ = 1 / (1 + *k*) with *k* = −*ψ*_min_ / *ψ*_max_: the stronger the killing relative to growth, the shorter the time above the MIC that suffices. With the full Hill response, growth is only partly inhibited just below the MIC and killing is not maximal just above it, so two regimens with equal time above the MIC need not give the same net population change. The binary step-function approximation underestimates the MID by up to almost an order of magnitude for tetracycline (SI Appendix G). We therefore use the full dose-response curves.

We show two examples of MID / *T* curves in Figure 2, using parameters for the five antibiotics from Regoes et al. [7] (SI Appendix A.1.1). These parameter values are taken from an *in vitro* study using *E. coli*, which is not the infection these drugs are usually used to treat, but can provide us with big-picture insights. Intuitively, one might expect the MID / *T* curve to be approximately flat for antibiotics whose efficacy tracks AUC/MIC, to increase monotonically for those tracking %*T*_>MIC_, and to show an interior minimum for those tracking *C*_max_/MIC. In practice, many drugs track a combination of these indices, or different indices for different endpoints (e.g., rifampin), which motivates a single threshold that integrates the full PK/PD dynamics, such as the MID.

**Fig. 2.**
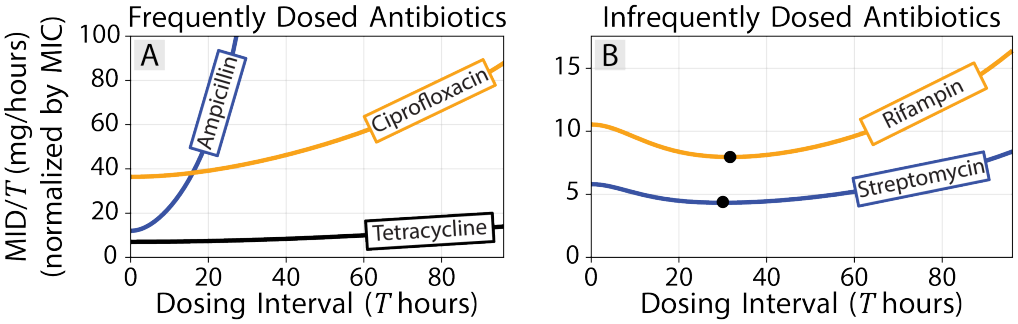
Behavior of MID / *T* scaled by MIC for five antibiotics using PD fits from Regoes et al. [7] (parameters in SI Appendix A.1). (A) Ampicillin, ciprofloxacin, and tetracycline are commonly dosed frequently or continuously; their MID/ *T* curves exhibit no minima. (B) Rifampin and streptomycin are commonly dosed infrequently (e.g., ≤once per day). Their MID / *T* curves exhibit minima, showing optimal dosing intervals *T* which minimize antibiotic exposure per unit time (rifampin: *T ≈* 32 h, MID *≈* 3000 mg; streptomycin: *T ≈* 30 h, MID *≈* 2400 mg). Note that these values are for *in vitro* treatment of *E. coli* (SI Appendix E.3.1).

Ampicillin is a *β*-lactam often dosed every 4–6 hours for serious infections, with continuous infusion used in selected contexts to increase %*T*_>MIC_ [10, 14, 15]. Ciprofloxacin and tetracycline are also commonly dosed frequently, up to 2– 4 times per day [16, 17], while rifampin and streptomycin are typically dosed less frequently, from once daily to several times per week [18]. The optimal dosing intervals *T* minimizing antibiotic exposure per unit time for rifampin and streptomycin are highlighted in the figure around 30–32 hours, while ampicillin’s MID/ *T* curve rises steeply with *T* and those of ciprofloxacin and tetracycline are nearly flat (SI Appendix E.3.1), broadly consistent with how these drugs are dosed in practice, and showing that this framework can recover clinically relevant dosing schedules even using a simple growth rate model.

### Relationship Between the MIC, the MID, and Resistance: *N. gonorrhoeae* and Ceftriaxone

To illustrate the relationship between MIC, MID, and resistance, we consider a contemporary clinical example: treatment of *N. gonorrhoeae* (NG) with ceftriaxone (CRO). Uncomplicated urogenital, rectal, and pharyngeal gonorrhea is generally treated with a single intramuscular ceftriaxone dose of 500–1000 mg [13, 19]. Repeated ceftriaxone dosing, typically every 24 hours for at least 7 days, is used for disseminated or complicated infections such as arthritis and meningitis [20].

Pharyngeal NG infections are a larger AMR concern than urogenital infections due to a lower incidence of symptoms and lower CRO penetration into tonsillar tissue. Infections with an elevated MIC may persist during treatment that would clear the infection in other sites because the antibiotic concentration in the tonsils may be lower than plasma concentrations [21–23]. Using 2016–2023 CDC Gonococcal Isolate Surveillance Project (GISP) sentinel surveillance data [24, 25] and 2016– 2025 surveillance data from the Norwegian Institute of Public Health (SI Appendix A), we identify annual maximum CRO MICs and calculate the corresponding maximum MID values in Fig. 3, treating reported MICs as proxies for the pharmacodynamic MIC of Eq. (2) (SI Appendix A.1.1). We use PK/PD parameters from the literature (SI Appendix A.1.1), including PD parameters for the WHO X reference strain (resistant according to the EUCAST ceftriaxone breakpoint, MIC > 0.125 mg/L [26]) [27], and PK properties for urogenital and pharyngeal exposure. For WHO X itself, the MID is 215 mg (urogenital) and 537 mg (pharyngeal) (SI Appendix Table D7). SI Appendix Table D8 includes corresponding values for the WHO F reference strain (susceptible).

**Fig. 3.**
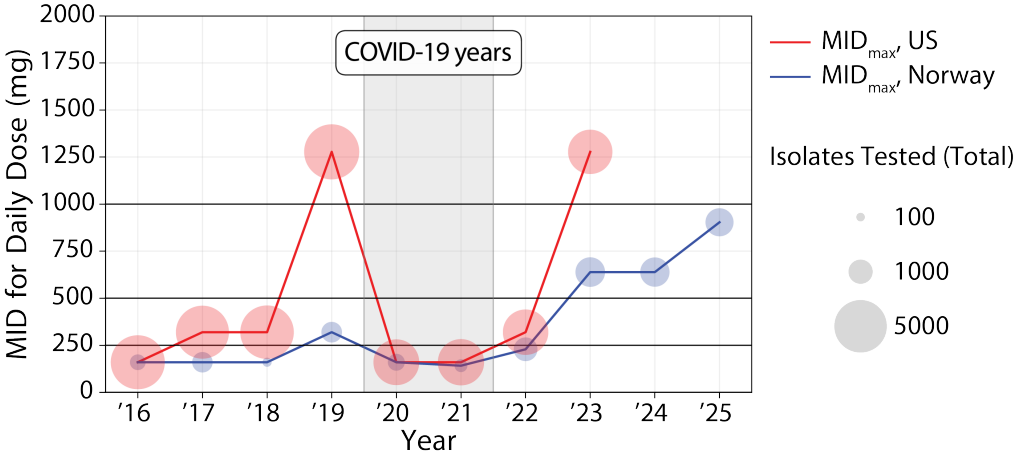
Maximum MID values for CRO treatment against NG in the USA (2016–2023) and Norway (2016–2025), using pharyngeal PK and WHO X pharmacodynamic parameters. Full data and expanded figures in SI Appendix A.1.2.

Together, the maximum MID values translate the upper-tail “MIC drift” in NG under CRO treatment [22, 28] into dose units. Although over 99% of reported isolates remain highly susceptible, the most resistant outliers are increasing over time. The ~300 mg MID in 2017–2018 and the 2019 spike are consistent with the 2020 CDC increase from 250 to 500 mg [13]. While 250 mg exceeds the MID for most isolates, Fig. 3 predicts that 250, 500, and even 1000 mg may be insufficient for the most resistant pharyngeal. Despite reduced reporting during COVID-19, both timelines show a post-pandemic increase in the most resistant isolates, supporting higher CRO doses for these infections.

Though not the case in general (SI Appendix E.3.2), for CRO treatment of NG the MID is most strongly influenced by the MIC: the MIC can vary by 2–5 orders of magnitude between sensitive and resistant strains, while *k* = −*ψ*_min_ / *ψ*_max_ varies only by a factor of 2–3. Thus, as resistance increases and the MIC shifts upwards, the MID will increase in response, being influenced more by NG’s MIC than by fitness costs (SI Appendix Table D8).

Ceftriaxone is typically dosed in a single injection. The generalization of the MID, MID^( *μ*)^, can be used to determine the dose size to achieve a desired reduction in bacteria after *N* doses (SI Appendix D.2.3). Fig. 4 shows the dose sizes required to achieve a 7-log_10_ reduction in bacterial population after *N* ∈ {1, 2, …, 10} daily doses for the resistant WHO X strain under pharyngeal and urogenital PK assumptions. For a fixed total reduction, the per-dose requirement approaches the MID as more doses are administered (SI Appendix E.2). Thus, the MID serves as a lower bound for required dose size at a given dosing interval; if the MID is already too large for feasible treatment, increasing the number of doses is insufficient. Instead, one might consider shortening the dosing interval (SI Appendix E.1), continuous IV treatment [29], or combination therapy [23]. In Fig. 4, although a standard 1000 mg single CRO dose would not achieve even a 3-log_10_ reduction in the resistant pharyngeal case (1185 mg, SI Appendix Table D10), four or more daily doses bring the dose required for a 7-log_10_ reduction to ≤1000 mg. This is consistent with extended treatment for complicated infections [20] and supports evaluating longer CRO treatment as MICs rise. The ordering of treatment difficulty implied by the MIDs (WHO F under plasma exposure, then WHO X under plasma exposure, then WHO X under pharyngeal exposure; SI Appendix Table D7) qualitatively matches the outcomes of an independent hollow-fiber infection model that simulated single intramuscular ceftriaxone doses [30] (SI Appendix F).

**Fig. 4.**
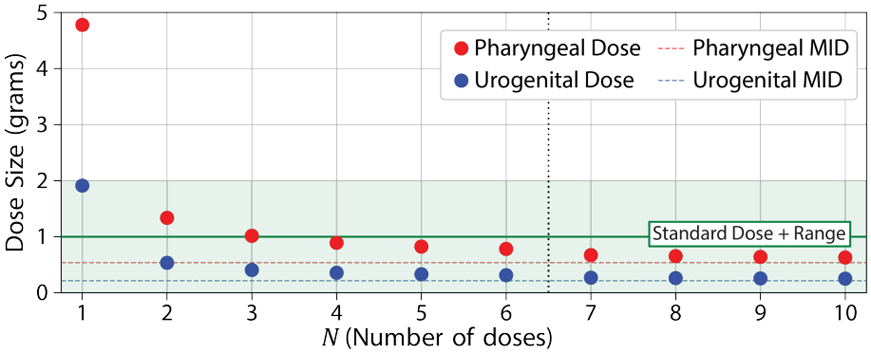
MID with reduction doses to achieve a 7-log_10_ reduction in bacterial population after *N* = 1, 2, …, 10 daily (24-hr) doses for the resistant WHO X strain in pharyngeal and urogenital infections. The black dotted line indicates a change in the MID calculation method (left: transient first-dose; right: periodic steady-state calculation; see SI Appendix D.2.4). SI Appendix Tables D9 and D10 show expanded versions with reduction levels for both urogenital and pharyngeal infections.

## Discussion

Antibiotic susceptibility testing is based on MICs, yet MICs alone are difficult to use when planning doses. A MIC is a fixed threshold concentration, whereas treatment exposes bacteria to concentrations both above and below. On its own, a MIC predicts the outcome only when the concentrations stay continuously either above or below this threshold. If not, success depends on the balance between regrowth at concentrations below and killing at concentrations above the MIC.

The minimum inhibitory dose (MID) goes beyond the static MIC threshold by introducing a quantity that depends on the regimen and the dosing interval. Rather than determining the concentration at which there is no net bacterial growth at a single time point, the MID states the dose level and dosing interval required to achieve no net growth over the entire dosing interval. By using existing dose-response and time-kill data, the MID makes the most of current experiments without requiring new methods. Its analytical expression shows how MIC shifts and accompanying changes in growth, killing, and response steepness (e.g., fitness costs, tolerance) act separately and together. Because the MID is a dose in milligrams rather than a plasma concentration or an exposure index, it can be compared directly with practical administration limits. An elevated MIC therefore need not mean that an antibiotic is set aside; the question becomes whether the required dose is achievable, although achievability does not in itself establish clinical efficacy or safety.

One of the main benefits of the MID is that it combines the effects typically described by individual PK/PD indices. For five antibiotics, MID / *T* accounts for the different dosing patterns of drugs given frequently, such as ampicillin, and those given less frequently, such as rifampin and streptomycin. This principle also applies to ceftriaxone. By combining strain-specific pharmacodynamic data with site-specific pharmacokinetic data, we can predict that treatment difficulty increases from WHO F based on plasma exposure to WHO X based on plasma exposure, and then to oropharyngeal exposure; this ordering is qualitatively consistent with independent hollow-fiber infection model experiments [30].

The MID describes the dose that divides bacterial elimination from growth. The MID^( *μ*)^ calculates the dose required to obtain a particular reduction after a certain number of doses, for example 1, 3, 7 or 28. This is particularly useful for turning resistance trends into concrete treatment strategies. If the maximum daily dose is fixed, the framework can estimate how many doses are needed to achieve the desired logarithmic reduction; if the treatment duration is fixed, it can calculate the necessary dose. The framework connects surveillance MIC data more directly to dosing decisions. It also highlights which other data (e.g., maximal growth rate to determine fitness costs and maximal kill rate to determine tolerance) are important to consider, even though large MIC changes may overshadow other parameters.

Several important limitations warrant mention. The main findings come from an analytically manageable model of unbounded growth with exponential one-compartment pharmacokinetics and, for much of the analysis, periodic dosing at steady state. Caution is needed when interpreting the numerical dose estimates, particularly in the case of short courses or single-dose treatments where transient dynamics are important. More realistic models might account for carrying capacity, heterogeneity, the emergence of resistance, or combination therapy. We assume that ceftriaxone resistance only changes the MIC. This is an informed simplification: exchanging the remaining pharmacodynamic parameters of the susceptible and the resistant reference strain changed the MID by about 1%, whereas the MIC differs by orders of magnitude, and the ceftriaxone-resistant lineages now spreading carry little or compensated fitness cost [31, 32]. Despite these simplifications, the MID reproduced established dosing patterns across antibiotic classes and, applied to surveillance isolates, was consistent with the ceftriaxone dose increases recommended in practice. Because the criterion itself does not depend on the particular model, we expect the key conclusion to remain valid as biological complexity increases: MICs and simple threshold-based surrogates are not by themselves reliable predictors of treatment success when doses are given repeatedly [33, 34]. More broadly, the MID follows from the interaction between periodic drug exposure and net population growth rather than from any property specific to bacteria, so the same reasoning may extend to other diseases treated with repeated dosing, such as viral infections or cancer, where replicating populations are also targeted by fluctuating drug concentrations.

To conclude, the MIC is a static threshold applied to a dynamic situation; in view of this, we introduced the MID as a dynamic equivalent. The MID combines the traditional PK/PD indices and illustrates how dosing requirements vary as the MIC rises, as well as how pharmacodynamic changes in resistant mutants, such as fitness costs or tolerance, can be taken into account. The benefit of the MID is that it reflects current dosing practices across antibiotic classes and can guide dosing adjustments as MIC values change.

## Data availability

The code supporting the results of this study is available at https://github.com/leahchilders/minimum-inhibitory-dose. The Norwegian antibiotic susceptibility data analyzed in this study were provided by the Norwegian Institute of Public Health (NIPH). The underlying isolate-level data are not publicly available; all aggregate results necessary to support the findings of this study are presented in the manuscript and supplementary material.

## Author contributions

L.C., P.A.z.W., and J.M.C. designed the research; L.C. and J.M.C. developed the mathematical models; B.B. collected and S.A. requisitioned and curated the Norwegian data; L.C. performed the mathematical analysis and conducted numerical simulations; and L.C., P.A.z.W., and J.M.C. analyzed the results and wrote the paper; all authors reviewed and approved the manuscript.

## Competing interests statement

J.M.C. has served as a consultant for Excision BioTherapeutics and Merck. The other authors declare no competing interests.

## Acknowledgments

J.M.C. acknowledges the support of the National Institutes of Health (grant no. R01-OD011095). P.A.z.W. acknowledges the support of the Research Council of Norway (grant no. 262686). The authors used Grammarly for grammar checking and ChatGPT (OpenAI; GPT-6) and Claude (Anthropic; Fable 5.2) for reviewer-style feedback on a draft. No research, analyses, or figures were generated by AI, and the authors take full responsibility for the content.

## Notes

https://github.com/leahchilders/minimum-inhibitory-dose

### Summary of Updates

Author order on bioRxiv metadata was incorrect and has been correct. The correct author order is: Leah Childers, Soren Abel, Bente Borud, Pia Abel zur Wiesch, Jessica M. Conway. Manuscript is unaffected and already had the correct author order.

