## Supplemental Material (PDF) for "The minimum inhibitory dose (MID): a dynamic alternative to the minimum inhibitory concentration (MIC) for guiding antibiotic treatment"

December 3, 2026

**F Comparison with Independent Hollow-Fibre Infection Model Outcomes 28**

**G Binary-PD Approximation Drawbacks 29**

### A Data and Code Availability

Published data used in this work are available in the cited literature. Specific data tables used in the main text and supplementary material are provided below. The surveillance data from the Norwegian Institute of Public Health are described below but are not publicly available. The code used to numerically calculate and analyze the MID and generate selected figures is available at https://github.com/leahchilders/minimum-inhibitory-dose. Additionally, all ceftriaxone against *Neisseria gonorrhoeae* pharmacodynamic parameter values identified in peer-reviewed literature during preparation of this work are compiled in a publicly available database at https://github.com/leahchilders/CeftriaxoneDatabase.

#### A.1 Parameter and Data Tables

| **Parameter** | **Units** | **Description** |
| --- | --- | --- |
| $\psi_{\max}$ | $\log_{10} \mathrm{h}^{-1}$ | Maximum growth rate of bacteria in absence of antibiotics |
| $\psi_{\min}$ | $\log_{10} \mathrm{h}^{-1}$ | Minimum growth rate of bacteria in saturating concentrations of antibiotics |
| $n$ | – | Hill coefficient (steepness of dose-response curve) |
| MIC | mg/L | Minimum inhibitory concentration |
| $\tau_{\text{half}}$ | h | Half-life of antibiotic |
| $\alpha$ | $\mathrm{h}^{-1}$ | $\ln(2)/\tau_{\text{half}}$ |
| $V_d$ | L | Volume of distribution |
| $E_{\max}$ | $\log_{10} \mathrm{h}^{-1}$ | Maximum effect of antibiotic on growth rate |
| $EC_{50}$ | mg/L | Antibiotic concentration producing half of the maximum antibiotic effect |
| $A$ | mg/L or mg | Antibiotic concentration (or dose when scaled) |
| $A_0$ | mg/L or mg | Initial antibiotic concentration (or dose when scaled) |
| $T$ | h | Dose period |

Table A1: Descriptions of parameters used throughout this work.

##### A.1.1 PK/PD Parameter Values

Table A2 gives the parameter values used for the five drugs from Regoes et al. [40] in Figure 2 and Figure E5. The values for $\psi_{\max}, \psi_{\min}, \mathrm{MIC}$, and $n$ are taken directly from Regoes et al. [40], and the values for the half-lives $\tau_{\text{half}}$ and the volume of distribution $V_d$ are taken from various literature sources as cited in the table. We use a standard adult body weight of 70 kg throughout. Note that Regoes et al. reports growth-rate parameters as hourly changes in $\log_{10}$ bacterial density while Gubenšek et al. reports growth-rate parameters as hourly changes in $\log_e$ bacterial density.

| Parameter | Cipro. | Ampicillin | Rifampin | Streptomycin | Tetracycline |
| --- | --- | --- | --- | --- | --- |
| $\psi_{\max}$ ($\log_{10} \mathrm{h}^{-1}$) | 0.88 | 0.75 | 0.70 | 0.89 | 0.81 |
| $\psi_{\min}$ ($\log_{10} \mathrm{h}^{-1}$) | −6.5 | −4.0 | −4.3 | −8.8 | −8.1 |
| MIC (mg/L) | 0.017 | 3.4 | 12.0 | 18.5 | 0.67 |
| $n$ | 1.1 | 0.75 | 2.5 | 1.9 | 0.61 |
| $\tau_{\text{half}}$ (hr) | 4 [8] | 1 [39] | 3.5 [42] | 2.5 [47, 53] | 9 [35] |
| $V_d$ (L) | 210 [9] | 17.29 [19] | 53.2 [50] | 21.0 [53] | 91 [1] |

Table A2: Parameter values for the five drugs from Regoes et al. [40] used in Figures 2 and E5. Values without citation are taken directly from Regoes et al. [40].

Table A3 gives the parameter values used for ceftriaxone against multiple strains of *Neisseria gonorrhoeae* in the Results section. The values for $\psi_{\max}, \psi_{\min}, \text{MIC}$, and $n$ for WHO F and WHO X are taken from Gubenšek et al. [23], and the values for the half-life $\tau_{\text{half}}$ and the volume of distribution $V_d$ are taken from the cited literature. The parameter $f_u$ is the unbound fraction of ceftriaxone in plasma, which is low because of high protein binding [41]. The “Illustrative midpoint” parameter set is a calculated column.

##### A.1.2 MIC Surveillance Data: 2016–2025 *N. gonorrhoeae* MIC Distributions for Ceftriaxone in the United States and Norway

To summarize MIC distributions and calculate model-derived MID values for ceftriaxone against *N. gonorrhoeae*, we used publicly available data from the CDC Gonococcal Isolate Surveillance Project (GISP) for 2016–2023. GISP is a sentinel surveillance system based primarily on urethral isolates from symptomatic men attending participating STI clinics and is not designed to be nationally representative [14, 15]. We also used unpublished Norwegian national surveillance data from the Norwegian Institute of Public Health for 2016–2025 (Table A5). To process the Norwegian data, we used the raw reported measurements and calculated the geometric mean when multiple samples were tested for a single patient.

### B Different Parameterizations for Pharmacodynamics

Throughout this work, we use two different parameterizations for the dose-response curve $R$. The first is the standard $E_{\max}$ model [3, 26] given by

$$R(A) = \psi_{\max} - E_{\max} \frac{A^n}{EC_{50}^n + A^n} \tag{B1}$$

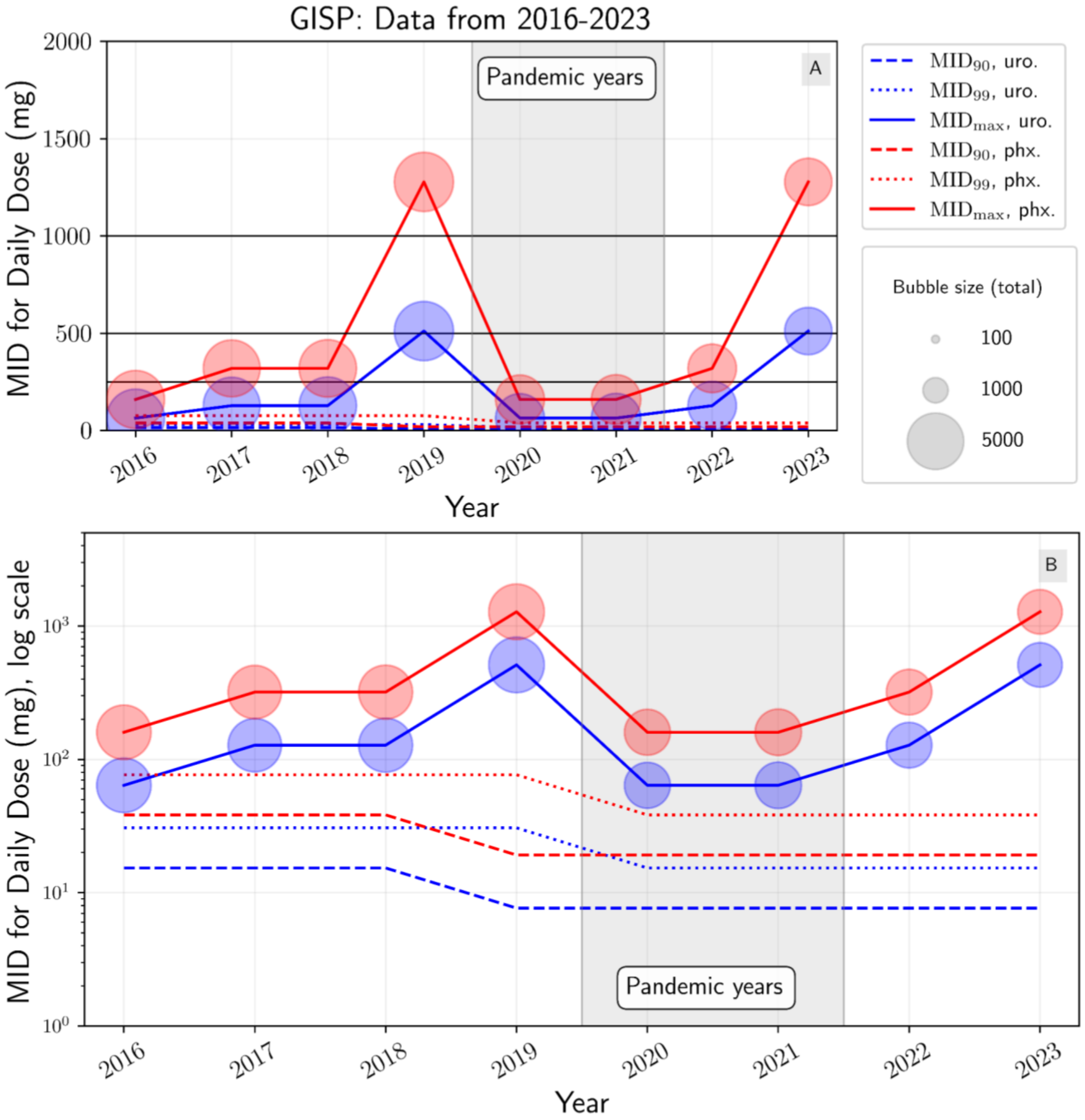

Figure A1: Expanded figure showing annual model-derived MID summaries for United States GISP data. Data in Table A4.

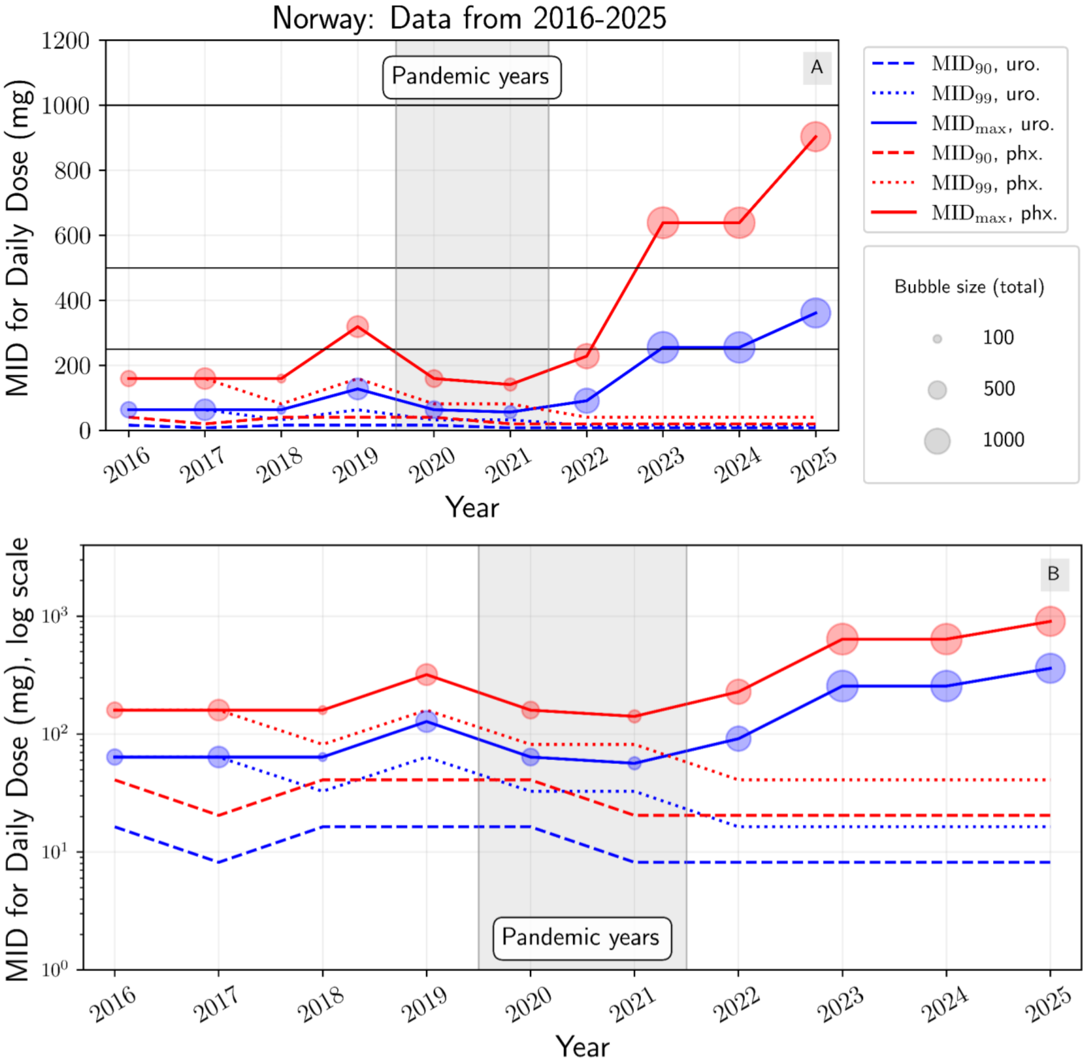

Figure A2: Expanded figure showing annual model-derived MID summaries for Norwegian surveillance data. Data in Table A5.

| **PD Parameter** | **WHO F** (susceptible) | **WHO X** (resistant) | **Illustrative midpoint** |
| --- | --- | --- | --- |
| $\psi_{\max}$ ($\log_e \mathrm{h}^{-1}$) | 0.79 | 0.54 | 0.665 |
| $\psi_{\min}$ ($\log_e \mathrm{h}^{-1}$) | $-2.00$ | $-0.76$ | $-1.38$ |
| MIC (mg/L) | 0.00012 | 0.42 | 0.015 |
| $n$ | 0.78 | 1.70 | 1.24 |

| **PK Parameter** | **Urogenital** | **Pharyngeal** |
| --- | --- | --- |
| $f_u$ | 0.05 [48] | 0.1 [2, 11] |
| Ratio to plasma conc. | – | 0.2 [29] |
| $\tau_{1/2}$ (h) | 7.5 [48] | |
| $V_d$ (L) | 10 [22, 41] | |
| IM Bioavailability | 1.00 [16] | |

Table A3: Parameter value sets for ceftriaxone against *N. gonorrhoeae* used in the Results section. WHO F and WHO X are World Health Organization reference strains. The Illustrative midpoint parameter set uses the arithmetic midpoint of the WHO F and WHO X values for $\psi_{\min}$, $\psi_{\max}$, and $n$. Its MIC value of 0.015 mg/L was chosen to be a GISP-reported MIC value which is, on a log-scale, approximately the midpoint of the MIC of the WHO F strain and the highly resistant strains being reported by GISP [14, 15]. This value is only used in one figure (Figure E10) where its value does not impact the behavior the figure is showing. The WHO F and WHO X MIC values in the fitted pharmacodynamic parameter sets are pharmacodynamic MICs (zMIC) estimated by Gubenšek et al., rather than conventional endpoint MICs [23].

| **Reported MIC (mg/L)** | $\leqslant 0.008$ | 0.015 | 0.03 | 0.06 | 0.125 | 0.25 | 0.5 | $\geqslant 1$ | **Total** |
| --- | --- | --- | --- | --- | --- | --- | --- | --- | --- |
| **2016** | 3619 | 1036 | 419 | 168 | 14 | 0 | 0 | 0 | 5256 |
| **2017** | 3553 | 976 | 417 | 105 | 7 | 3 | 0 | 0 | 5061 |
| **2018** | 3477 | 1141 | 447 | 86 | 8 | 1 | 0 | 0 | 5160 |
| **2019** | 3590 | 1417 | 390 | 75 | 7 | 0 | 0 | 1 | 5480 |
| **2020** | 2574 | 889 | 250 | 25 | 3 | 0 | 0 | 0 | 3741 |
| **2021** | 2697 | 954 | 158 | 11 | 3 | 0 | 0 | 0 | 3823 |
| **2022** | 2579 | 927 | 162 | 15 | 0 | 1 | 0 | 0 | 3684 |
| **2023** | 2267 | 962 | 247 | 23 | 1 | 1 | 0 | 1 | 3502 |

Table A4: Reported MIC distribution by number of isolates for ceftriaxone against *N. gonorrhoeae* by the GISP program [14, 15] in the United States 2016–2023.

| **Year** | $\text{MIC}_{90}$ | $\text{MIC}_{99}$ | $\text{MIC}_{\max}$ | **Total samples** |
|---|---|---|---|---|
| **2016** | 0.032 | 0.125 | 0.125 | 380 |
| **2017** | 0.016 | 0.125 | 0.125 | 682 |
| **2018** | 0.032 | 0.064 | 0.125 | 108 |
| **2019** | 0.032 | 0.125 | 0.250 | 696 |
| **2020** | 0.032 | 0.064 | 0.125 | 451 |
| **2021** | 0.016 | 0.064 | 0.111 | 242 |
| **2022** | 0.016 | 0.032 | 0.179 | 937 |
| **2023** | 0.016 | 0.032 | 0.500 | 1501 |
| **2024** | 0.016 | 0.032 | 0.500 | 1471 |
| **2025** | 0.016 | 0.032 | 0.707 | 1343 |

Table A5: Annual ceftriaxone $\text{MIC}_{90}$, $\text{MIC}_{99}$, and maximum MIC values (mg/L) in the surveillance dataset from the Norwegian Institute of Public Health, 2016–2025.

where $A$ is the antibiotic concentration, $E_{\max}$ is the maximum effect of the antibiotic on the new growth rate, $\psi_{\max}$ is the maximum growth rate of the bacteria in absence of antibiotics, $n$ is the Hill coefficient, and $EC_{50}$ is the antibiotic concentration producing an effect of $E_{\max}/2$. The second is the Regoes et al. parametrization [40], given by

$$
\begin{aligned}
R(A) &= \psi_{\max} - (\psi_{\max} - \psi_{\min}) \frac{\left(\frac{A}{\text{MIC}}\right)^n}{\left(\frac{A}{\text{MIC}}\right)^n - \frac{\psi_{\min}}{\psi_{\max}}} \\
&= \psi_{\max} - (\psi_{\max} - \psi_{\min}) \frac{A^n}{A^n - \frac{\psi_{\min}}{\psi_{\max}} \text{MIC}^n}
\end{aligned}
$$

where $\psi_{\max}$ is the maximum growth rate of the bacteria in absence of antibiotics, $\psi_{\min}$ is the minimum growth rate of the bacteria at high antibiotic concentrations, MIC is the minimum inhibitory concentration, and $n$ is the Hill coefficient. We can then convert between these two parameterizations as follows:

$$E_{\max} = \psi_{\max} - \psi_{\min}$$

$$EC_{50}^n = -\frac{\psi_{\min}}{\psi_{\max}} \text{MIC}^n \implies EC_{50} = \text{MIC} \left(-\frac{\psi_{\min}}{\psi_{\max}}\right)^{1/n}$$

So if we want to relate the MID to the MIC, we make the above substitutions to the expression at the end of Appendix D.2.2 to get

$$\text{MID} = \text{MIC} \left(1 - e^{-\alpha T}\right) \left(\frac{-\psi_{\min}}{\psi_{\max}} \cdot \frac{e^{\frac{\psi_{\max} \alpha n T}{\psi_{\max} - \psi_{\min}}} - 1}{1 - e^{\alpha n T \left(\frac{\psi_{\max}}{\psi_{\max} - \psi_{\min}} - 1\right)}}\right)^{1/n}$$

where $k = -\psi_{\min}/\psi_{\max}$. We use the $E_{\max}$ parametrization for most of the theoretical calculations and we use the Regoes parametrization in the main text to incorporate real data and to relate the MID to the MIC.

### C Periodic Asymptote of the Antibiotic Concentration Function

We will derive the periodic asymptote $A(t)$, given in Eq. (3), of the antibiotic concentration function $A_{\text{true}}(t)$ given by Eq. (C2). We consider an antibiotic dosing regimen where a dose of size $A_0$ is given every $T$ units of time. We will assume it distributes instantaneously and decays exponentially with rate $\alpha$, so accumulation occurs over time. The “true” concentration of the antibiotic under this regime is given by

$$A_{\text{true}}(t) = A_0 \left( \sum_{j=1}^{\left\lfloor \frac{t}{T} \right\rfloor + 1} e^{(1-j)\alpha T} \right) e^{-\alpha(t \bmod T)}. \tag{C2}$$

We can take the limit of the “peaks” of $A_{\text{true}}(t)$ as $t \to \infty$. Note that the peaks occur at times $t = mT$ for $m = 1, 2, ....$ Then we define

$$\begin{aligned}
M := \lim_{m \to \infty} A_{\text{true}}(mT) = A_0 \sum_{j=1}^{\infty} e^{(1-j)\alpha T} &= A_0 e^{\alpha T} \sum_{j=1}^{\infty} e^{-j\alpha T} \\
&= A_0 e^{\alpha T} \left( \frac{e^{-\alpha T}}{1 - e^{-\alpha T}} \right) \qquad \text{since } \alpha T > 0 \\
&= \frac{A_0}{1 - e^{-\alpha T}}.
\end{aligned}$$

And thus our periodic asymptote is given by

$$A(t) = \frac{A_0}{1 - e^{-\alpha T}} e^{-\alpha(t \bmod T)}$$

as claimed. Both $A_{\text{true}}(t)$ and $A(t)$ are shown in Figure D4A.

#### C.1 Convergence to the Periodic Asymptote: In General and for Ceftriaxone

When calculating the MID using Floquet theory, we are interested in the long-term behavior of the system, so using the periodic asymptote $A(t)$ is the natural choice. However, it is also important to consider how quickly the system converges to this asymptote since we make claims about the generalized $\text{MID}^{(\mu)}$ for finite doses, where transient behavior may play a larger role. In general, the convergence to the periodic

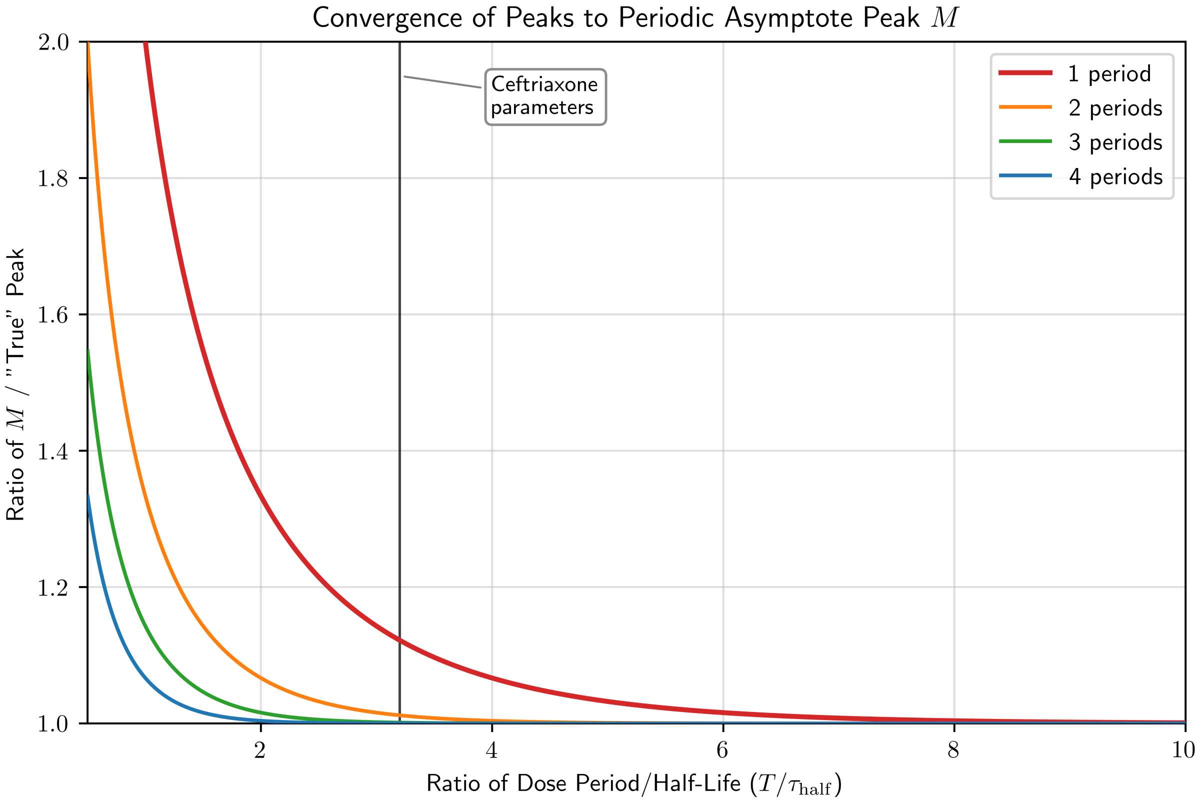

Figure C3: Convergence of antibiotic concentration to periodic asymptote. We calculate the ratio of the peak of the periodic asymptote to the peak of the antibiotic concentration at the $N^{\text{th}}$ dose ($N = 1, 2, 3, 4$) as a function of $\frac{T}{\tau_{\text{half}}}$. We use normalized units of $A_0 = 1$ and $\tau_{\text{half}} = 1$ for this plot. Ceftriaxone dosed daily has $\frac{T}{\tau_{\text{half}}} = 3.2$.

system will depend on the relationship between the dosing interval $T$ and the half-life $\tau_{\text{half}}$. This is illustrated in Figure C3, where we plot the ratio of the peak of the periodic asymptote, $M = \frac{A_0}{1-e^{-\alpha T}}$ to the peak of the antibiotic concentration at the $N^{\text{th}}$ dose ($N = 1, 2, 3, 4$) as a function of the ratio $\frac{T}{\tau_{\text{half}}}$. We can see that for larger values of $\frac{T}{\tau_{\text{half}}}$, the antibiotic concentration converges very quickly, and for smaller values of $\frac{T}{\tau_{\text{half}}}$, the convergence is slower.

For the specific case of ceftriaxone dosed daily, $\frac{T}{\tau_{\text{half}}} = 3.2$, which is shown as a vertical line in Figure C3. We can then calculate the exact percent difference between $M$ and the peak of the antibiotic concentration at each dose for ceftriaxone specifically, which is given in Table C6. We can see that the difference is quite large for the first dose, around 1% for the second dose, and essentially negligible for subsequent doses. However, the

| **Dose Number ($N$)** | 1 | 2 | 3 | 4 |
|---|---|---|---|---|
| **Percent Difference** | 12.2% | 1.2% | 0.13% | 0.014% |

Table C6: Percent difference between the peak of the periodic asymptote $M$ and the peak of the antibiotic concentration at the $n^{\text{th}}$ dose for ceftriaxone dosed daily.

periodic profile over-estimates the concentration of early doses, so the resulting under-estimate of the required dose accumulates over a short course. To keep this cumulative under-estimate small ($< 2\%$) and the system periodic, we assume steady state has not been reached for $N-$dose regimens where $N < 7$ ($A(t) = A_0 e^{-\alpha(t \bmod T)}$) and that steady state has been reached for $N \geqslant 7$ ($A(t) = \frac{A_0}{1-e^{-\alpha T}} e^{-\alpha(t \bmod T)}$) when calculating the MID and $\text{MID}^{(\mu)}$ values for ceftriaxone (Appendix D.2.4).

### D Mathematical Methods for Calculating the Floquet Multipliers

#### D.1 General Floquet Theory Background

*The following results are taken from [27] with the piecewise-continuous Lebesgue-integrable generalization from [25, 33]*:

A Floquet system is one of the form

$$x' = A(t)x$$

where $A(t)$ is a (piecewise-)continuous, Lebesgue-integrable periodic $n \times n$ matrix function with smallest period $\omega$. If $\phi$ is a fundamental matrix solution of the system, then the eigenvalues $\mu$ of $C := \phi^{-1}(0)\phi(\omega)$ are called the Floquet multipliers of the system. A result of Floquet theory states that the system has a nontrivial periodic solution if and only if $\mu = 1$ is a Floquet multiplier.

In one dimension, the Floquet multiplier is the ratio of the initial condition $x(\omega)$ to $x_0$, the value of the solution at the end of one period. We then have three cases for the behavior of the solution $x(t)$, depending on the value of the Floquet multiplier $\mu$:

I. $\mu = 1$: $x(t)$ is periodic with period $\omega$. Intuitively, since the ratio of $x(\omega)$ to $x_0$ is 1, the solution returns to its initial value after one period, and since $A(t)$ is periodic, the solution must also be periodic, like the black curve (“Regimen MID”) in Figure 1B.

II. $|\mu| < 1$: $x(t)$ decreases globally (not necessarily locally). This is shown by the blue curve (“Regimen $A_{0,D}$”) in Figure 1B.

III. $|\mu| > 1$: $x(t)$ increases globally (not necessarily locally). This is shown by the orange curve (“Regimen $A_{0,G}$”) in Figure 1B.

#### D.2 Analytic Calculation of Floquet Multipliers in One Dimension

In the Methods of the main text, we define the standard growth rate model, dose-response curves of the form of a Hill function, and an exponentially decaying periodic antibiotic regimen. In this case (and simpler cases such as the step function approximation we will also talk about in this section), we can calculate the Floquet multipliers analytically. We begin with a step function approximation of the antibiotic concentration function to illustrate the method, and then we move on to the more realistic exponential decay PK function defined in Eq. (3).

##### D.2.1 Step Function PK Approximation for Periodic Dosing: MID

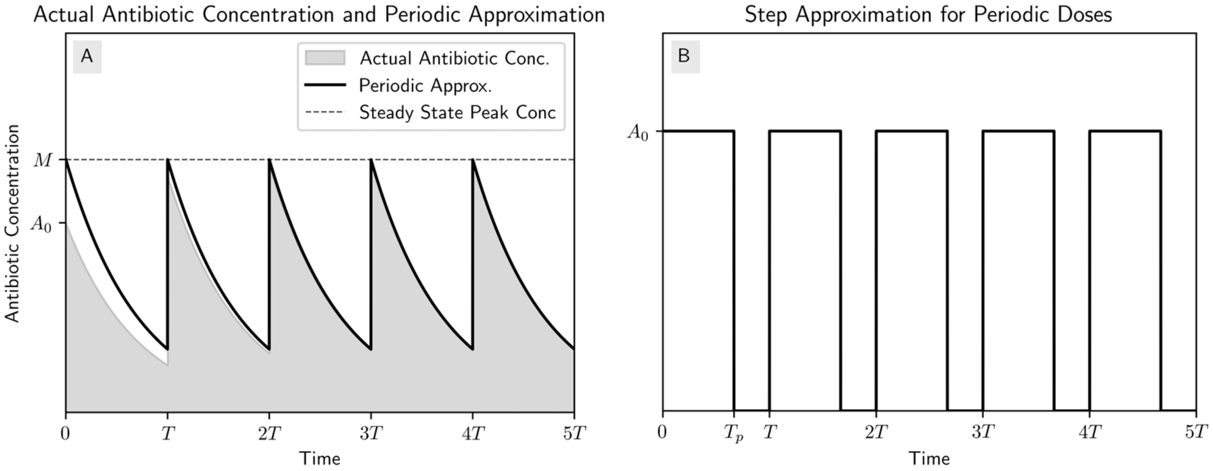

Figure D4: Periodic antibiotic concentration functions. (A) Comparison of the “true” repeated antibiotic concentration function $A_{\text{true}}(t)$ (shaded region) given by Eq. (C2) and the periodic asymptote $A(t)$ given by Eq. (3). (B) Step function approximation of antibiotic concentration, given by Eq. (D3).

As an example of applying Floquet theory to a system analytically, we will start by using a very simple step-function approximation of the periodic antibiotic concentration function and then transition to the definition of $A(t)$ given by Eq. (3); both are shown in Figure D4. The step PK function $A_{\text{step}}$ has value $A_0$ during the dose, which occurs periodically every $T$ time units and lasts $T_p$; the value of the function is 0 between the pulses. In other words, this approximation is given by

$$A_{\text{step}}(t) = A_0 \sum_{n=0}^{\infty} \chi_{[nT, nT+T_p]} \tag{D3}$$

where $T$ is the dosing interval, $T_p$ is the length of time the dose is being given, and $\chi$ is the indicator function. If we fix an arbitrary dose-response curve $R(A) = \psi_{\max} - H(A)$ where $\psi_{\max}$ is the maximum growth rate of the bacteria in the absence of antibiotics and $H(0) = 0$, we get the following:

$$R(A_{\text{step}}(t)) = \begin{cases} R(A_0), & t \in [0, T_p] \\ \psi_{\max}, & t \in [T_p, T]. \end{cases}$$

Note then that on the first period $[0, T]$,

$$F(t) := \int R(A(t))dt = \begin{cases} R(A_0)t, & t \in [0, T_p] \\ R(A_0)T_p + \psi_{\max}(t - T_p), & t \in [T_p, T]. \end{cases}$$

Then we can solve the ODE in Eq. (1) on $[0, T]$ with $b(0) = 1$ to get

$$\begin{aligned} \frac{db}{dt} &= R(A_{\text{step}}(t))b(t) \\ \ln(b) &= c + F(t) \\ b(t) &= e^c e^{F(t)} = e^{F(t)} && \text{since } b(0) = 1 \end{aligned}$$

Recall that the Floquet multiplier $\mu = \frac{b(T)}{b(0)}$, so to find the MID, we need to find the value of $A_0$ which makes $\mu = 1$, which since $b(0) = 1$, is the value of $A_0$ such that $b(T) = 1$. Note

$$b(T) = e^{F(T)} = e^{R(A_0)T_p + \psi_{\max}(T - T_p)}$$

and so we need to solve

$$R(A_0)T_p + \psi_{\max}(T - T_p) = 0$$

for $A_0$. This gives us the following expression relating the MID to other quantities:

$$R(A_0) = \frac{(T_p - T)\psi_{\max}}{T_p}.$$

If we assume $R$ is strictly monotone, then $A_0$, if it exists, is unique. However, in practice, if $A_0$ is not unique, we may want to choose the smallest value of $A_0$ which satisfies the equation, and if $\nexists A_0$ which satisfies the equation, we can conclude that there is no MID for the given parameters (which means either the bacterial population will never be eliminated or the bacterial population will always be eliminated, depending on the specific parameters of the model).

If we know the formula for $R$, we may be able to go a step further and get an exact expression for the MID. As an example where this works, we will now derive the expression for the MID using this step function approximation for $A(t)$ with the Regoes et al. dose-response curve model in Eq. (2). Our MID will be the value of $A_0$ which satisfies

$$R(A_0) = \psi_{\max} - (\psi_{\max} - \psi_{\min}) \frac{A_0^n}{A_0^n - \frac{\psi_{\min}}{\psi_{\max}} \text{MIC}^n} = \frac{(T_p - T)\psi_{\max}}{T_p}.$$

Solving for $A_0$ we get

$$\text{MID} = \text{MIC} \left( \frac{-\psi_{\min}}{\psi_{\max}} \cdot \frac{T\psi_{\max}}{T_p(\psi_{\max} - \psi_{\min}) - T\psi_{\max}} \right)^{1/n}.$$

To recapitulate, if the initial dose $A_0 > \text{MID}$, the bacterial population declines from period to period, whereas if $A_0 < \text{MID}$, it grows from period to period (and in the standard growth-rate model, growth is unbounded). Analytic expressions such as this can help us understand how the MID changes as a function of the period $T$ and other parameters of the model. For example, we know that if $T > T_p(1 - \frac{\psi_{\min}}{\psi_{\max}})$, there is no MID, so the bacterial population will never be eliminated regardless of the initial dose.

For the step function approximation of pharmacokinetics, the lack of realism of the dosing regimen makes most of what is analytically implied by the expression not meaningful, but it serves as a template for how the MID can be calculated in more realistic models such as the more realistic definition of periodic antibiotic concentration given in Eq. (3).

##### D.2.2 Exponential Decay PK for Periodic Dosing: MID

We now derive the expression for the MID given by Eq. (4) following the same derivation outline as in Appendix D.2.1 using instead the antibiotic concentration function $A(t)$ given by Eq. (3), shown in Figure D4A. We will immediately use the $E_{\max}$ dose-response curve model in Eq. (B1) instead of generalizing first, and one can make the substitutions in Appendix B to obtain Eq. (4) exactly. First, we define the same shorthand as earlier:

$$M := \frac{A_0}{1 - e^{-\alpha T}}, \quad G := \psi_{\max}, \quad E := E_{\max}, \quad C := EC_{50}.$$

To calculate the MID, we only need to consider the dynamics during the first treatment period, $[0, T]$, on which our drug concentration function $A(t) = Me^{-\alpha t}$ (almost everywhere). As a preliminary, note

$$\int \frac{M^n e^{-\alpha n t}}{C^n + M^n e^{-\alpha n t}} dt = -\frac{1}{\alpha n} \ln \left( \frac{C^n}{M^n} + e^{-\alpha n t} \right).$$

WLOG, we set $b(0) = 1$. Then to calculate $b(T)$, we solve the ODE in Eq. (1) on the interval $[0, T]$. We have

$$
\begin{aligned}
\frac{db}{dt} = R(A(t))b(t) &= \left(G - E\frac{M^n e^{-\alpha n t}}{C^n + M^n e^{-\alpha n t}}\right) b(t) \\
\implies \ln(b) &= c + \int \left(G - E\frac{M^n e^{-\alpha n t}}{C^n + M^n e^{-\alpha n t}}\right) dt \\
b(t) &= ce^{Gt}\left(\frac{C^n}{M^n} + e^{-\alpha n t}\right)^{\frac{E}{\alpha n}} \quad \text{for } t \in [0, T].
\end{aligned}
$$

Since $b(0) = 1$, we find $c = \left(\frac{C^n}{M^n} + 1\right)^{-\frac{E}{\alpha n}}$. Thus, we can write the solution at time $t = T$ as

$$
b(T) = e^{GT}\left(\frac{\frac{C^n}{M^n} + e^{-\alpha n T}}{\frac{C^n}{M^n} + 1}\right)^{\frac{E}{\alpha n}}. \tag{D4}
$$

In one dimension, the Floquet multiplier $\mu = \frac{b(T)}{b(0)}$, so to find the MID we must solve $b(T) = 1$ for $A_0$. We will omit the algebra (which can be carried out using any symbolic algebra system), but we find

$$
\begin{aligned}
M &= C\left(\frac{e^{\frac{G\alpha n T}{E}} - 1}{1 - e^{\alpha n T\left(\frac{G}{E} - 1\right)}}\right)^{1/n} \\
\frac{A_0}{1 - e^{-\alpha T}} &= C\left(\frac{e^{\frac{G\alpha n T}{E}} - 1}{1 - e^{\alpha n T\left(\frac{G}{E} - 1\right)}}\right)^{1/n} \\
\implies A_0 &= C\left(1 - e^{-\alpha T}\right)\left(\frac{e^{\frac{G\alpha n T}{E}} - 1}{1 - e^{\alpha n T\left(\frac{G}{E} - 1\right)}}\right)^{1/n}
\end{aligned}
$$

as claimed.

##### D.2.3 Exponential Decay PK for Periodic Dosing: $\text{MID}^{(\mu)}$ Generalization

We now derive the expression for the dose sizes $\text{MID}^{(\mu)}$, used in the main text's Results, which yield a fixed reduction in the bacterial population after a fixed number of doses. We will use the same shorthand notation as in Appendix D.2.2, we will assume WLOG that $b(0) = 1$, and we will define $r$ to be the desired proportion of the initial bacterial population remaining after $N$ doses. For example, if we want a 99% reduction in the bacterial population after $N$ doses, we set $r = 0.01$.

For our 1-dimensional Floquet system with one Floquet multiplier, $\mu = \frac{b(T)}{b(0)}$, which is the ratio of the initial condition to the solution at the end of one period. Thus after $N$ periods,

$$b(NT) = b(0)\mu^N.$$

To achieve a reduction to overall proportion $r$ of the initial population after $N$ doses, since $b(0) = 1$, we need to solve

$$b(T) = \mu = r^{\frac{1}{N}}$$

so that

$$b(NT) = \left(r^{\frac{1}{N}}\right)^N = r.$$

Using the solution for $b(T)$ from Eq. (D4), we need to solve

$$e^{GT}\left(\frac{\frac{C^n}{M^n} + e^{-\alpha nT}}{\frac{C^n}{M^n} + 1}\right)^{\frac{E}{\alpha n}} = r^{\frac{1}{N}}$$

for $A_0$. Omitting the algebra, we find

$$\text{MID}^{(\mu)} = C\left(1 - e^{-\alpha T}\right)\left(\frac{e^{\frac{G\alpha nT}{E}} - r^{\frac{\alpha n}{EN}}}{r^{\frac{\alpha n}{EN}} - e^{\alpha nT\left(\frac{G}{E}-1\right)}}\right)^{1/n}. \tag{D5}$$

Note that if we set $r = 1$, we recover the expression for the MID given in Eq. (4), so the MID is a special case of this more general expression.

A final important note on the generalized $\text{MID}^{(\mu)}$ is that $\text{MID}^{(1)}$ (“the” MID) depends on the ratio $k = -\psi_{\min}/\psi_{\max}$ and does not depend on $\psi_{\max}$ and $\psi_{\min}$ separately, but $\text{MID}^{(\mu)}$ for $\mu \neq 1$ depends on $\psi_{\max}$ and $\psi_{\min}$ outside of the ratio $k$. This means that if we want to calculate $\text{MID}^{(\mu)}$ for the dose-response curves fit by Regoes et al., we need to multiply the growth rates $\psi_{\min}$ and $\psi_{\max}$ by $\ln(10)$ first to convert from $\log_{10}$ to natural log units.

Tables D9 and D10 are expanded versions of Figure 4 in the main text. We give the dose sizes necessary to achieve a 3-, 5-, and 7-$\log_{10}$ reduction in the bacterial population after 1, 3, 7, and 28 daily (24 hr) doses for ceftriaxone against *N. gonorrhoeae* using the WHO F and WHO X parameter sets from Table A3 for each location. See below for how these values were calculated.

Some of the dose sizes for the WHO X column of table D10 are significantly higher than recommended doses [2, 13, 44, 52], but they illustrate that current single-dose regimens for ceftriaxone against highly resistant strains of *N. gonorrhoeae* in a pharyngeal infection are unlikely to be effective. However, these tables also illustrate that lengthening treatment to a few doses quickly reduces the dose size back to within the typical range. Figure 4 explicitly shows this relationship by plotting $\text{MID}^{\mu}$ for 7-$\log_{10}$ reduction as a function of the number of doses for both resistant urogenital and pharyngeal infections

| **Parameter Set** | **Location** | **MID (mg)** |
| --- | --- | --- |
| **Susceptible (WHO F)** | Urogenital | 0.06 |
| | Pharyngeal | 0.15 |
| **Resistant (WHO X)** | Urogenital | 215 |
| | Pharyngeal | 537 |

Table D7: Minimum inhibitory doses for WHO F and WHO X under plasma/urogenital and estimated pharyngeal PK assumptions.

| **Yr** | **Strain** | **Loc.** | $\textbf{MID}_{50}$ **(mg)** | $\textbf{MID}_{90}$ | $\textbf{MID}_{99}$ | $\textbf{MID}_{\text{max}}$ |
| --- | --- | --- | --- | --- | --- | --- |
| **2016** | **Sus. (WHO F)** | Uro. | $\leqslant 4.04$ | 15.1 | 30.3 | 63.1 |
| | | Phx. | $\leqslant 10.1$ | 37.8 | 75.7 | 158 |
| | **Res. (WHO X)** | Uro. | $\leqslant 4.09$ | 15.3 | 30.7 | 63.9 |
| | | Phx. | $\leqslant 10.2$ | 38.3 | 76.7 | 160 |
| **2018** | **Sus.** | Uro. | $\leqslant 4.04$ | 15.1 | 30.3 | 126 |
| | | Phx. | $\leqslant 10.1$ | 37.8 | 75.7 | 315 |
| | **Res.** | Uro. | $\leqslant 4.09$ | 15.3 | 30.7 | 128 |
| | | Phx. | $\leqslant 10.2$ | 38.3 | 76.7 | 319 |
| **2019** | **Sus.** | Uro. | $\leqslant 4.04$ | 7.57 | 30.3 | $\geqslant 505$ |
| | | Phx. | $\leqslant 10.1$ | 18.9 | 75.7 | $\geqslant 1262$ |
| | **Res.** | Uro. | $\leqslant 4.09$ | 7.67 | 30.7 | $\geqslant 511$ |
| | | Phx. | $\leqslant 10.2$ | 19.2 | 76.7 | $\geqslant 1278$ |
| **2020** | **Sus.** | Uro. | $\leqslant 4.04$ | 7.57 | 15.1 | 63.1 |
| | | Phx. | $\leqslant 10.1$ | 18.9 | 37.8 | 158 |
| | **Res.** | Uro. | $\leqslant 4.09$ | 7.67 | 15.3 | 63.9 |
| | | Phx. | $\leqslant 10.2$ | 19.2 | 38.3 | 160 |
| **2023** | **Sus.** | Uro. | $\leqslant 4.04$ | 7.57 | 15.1 | $\geqslant 505$ |
| | | Phx. | $\leqslant 10.1$ | 18.9 | 37.8 | $\geqslant 1262$ |
| | **Res.** | Uro. | $\leqslant 4.09$ | 7.67 | 15.3 | $\geqslant 511$ |
| | | Phx. | $\leqslant 10.2$ | 19.2 | 38.3 | $\geqslant 1278$ |

Table D8: Expanded table of model-derived MID summaries for ceftriaxone against *N. gonorrhoeae*. MIC percentiles are based on the 2016–2023 GISP reporting [14, 15] per year; PD parameters are from Gubenšek et al. [23]. $\text{MID}_{50}$, $\text{MID}_{90}$, $\text{MID}_{99}$, and $\text{MID}_{\text{max}}$ correspond to the 50th, 90th, and 99th percentile MIC bins and the maximum reported MIC. See Appendix A.1 for data/parameter details.

| $N$ **(Number of doses)** | $r$ **(Total reduction in population)** | **WHO F (S)** | | **WHO X (R)** | |
|---|---|---|---|---|---|
| | | **Dose (mg)** | **Dose/MID** | **Dose (mg)** | **Dose/MID** |
| **1** | $\mathbf{10^{-3}}$ **(99.9%)** | 0.13 | 2.11 | 474 | 2.21 |
| | $\mathbf{10^{-5}}$ **(99.999%)** | 0.19 | 3.09 | 800 | 3.73 |
| | $\mathbf{10^{-7}}$ **(99.99999%)** | 0.27 | 4.50 | 1911 | 8.91 |
| **3** | $\mathbf{10^{-3}}$ | 0.08 | 1.40 | 301 | 1.40 |
| | $\mathbf{10^{-5}}$ | 0.10 | 1.61 | 350 | 1.63 |
| | $\mathbf{10^{-7}}$ | 0.11 | 1.85 | 406 | 1.89 |
| **7** | $\mathbf{10^{-3}}$ | 0.07 | 1.10 | 236 | 1.10 |
| | $\mathbf{10^{-5}}$ | 0.07 | 1.17 | 252 | 1.17 |
| | $\mathbf{10^{-7}}$ | 0.08 | 1.25 | 269 | 1.25 |
| **28** | $\mathbf{10^{-3}}$ | 0.06 | 1.02 | 220 | 1.02 |
| | $\mathbf{10^{-5}}$ | 0.06 | 1.04 | 223 | 1.04 |
| | $\mathbf{10^{-7}}$ | 0.06 | 1.06 | 227 | 1.06 |

Table D9: Expanded table for reduction in bacterial population after finite doses under plasma/urogenital PK assumptions. We calculate dose sizes necessary to achieve a 3-, 5-, and 7-$\log_{10}$ reduction in the bacterial population after 1, 3, 7, and 28 daily (24 hr) doses for ceftriaxone against *N. gonorrhoeae* using the WHO F (susceptible) and WHO X (resistant) parameter sets from Table A3.

with standard dose ranges marked. This supports evaluating whether one or two additional doses improve outcomes against highly resistant isolates.

##### D.2.4 Methods for Calculating MID and $\mathrm{MID}^{(\mu)}$ Tables

Below we describe how we calculate the MID and $\mathrm{MID}^{(\mu)}$ values for the main text and supplementary material.

- **Table D7**: We use the expression for the MID given in Eq. (4) with PK/PD parameters corresponding to the WHO F and WHO X parameter sets from Table A3. We use each strains' own MIC (contrasting the next method).

- **Figure 3 and expanded Table D8**: We use the expression for the MID given in Eq. (4) with PK/PD parameters corresponding to the WHO F and WHO X parameter sets from Table A3 *except* for the MIC. Instead, we substitute the annual $\mathrm{MIC}_{50}$, $\mathrm{MIC}_{90}$, $\mathrm{MIC}_{99}$, and $\mathrm{MIC}_{\max}$ values derived from Table A4 for the appropriate year. This means these model-derived MID summaries are not dosing recommendations for either strain in particular but are intended to represent the

| $N$ **(Number of doses)** | $r$ **(Total reduction in population)** | **WHO F (S)** | | **WHO X (R)** | |
|---|---|---|---|---|---|
| | | **Dose (mg)** | **Dose/MID** | **Dose (mg)** | **Dose/MID** |
| **1** | $\mathbf{10^{-3}}$ **(99.9%)** | 0.32 | 2.11 | 1185 | 2.21 |
| | $\mathbf{10^{-5}}$ **(99.999%)** | 0.47 | 3.09 | 2001 | 3.73 |
| | $\mathbf{10^{-7}}$ **(99.99999%)** | 0.68 | 4.50 | 4779 | 8.91 |
| **3** | $\mathbf{10^{-3}}$ | 0.21 | 1.40 | 753 | 1.40 |
| | $\mathbf{10^{-5}}$ | 0.24 | 1.61 | 874 | 1.63 |
| | $\mathbf{10^{-7}}$ | 0.28 | 1.85 | 1015 | 1.89 |
| **7** | $\mathbf{10^{-3}}$ | 0.17 | 1.10 | 591 | 1.10 |
| | $\mathbf{10^{-5}}$ | 0.18 | 1.17 | 630 | 1.17 |
| | $\mathbf{10^{-7}}$ | 0.19 | 1.25 | 671 | 1.25 |
| **28** | $\mathbf{10^{-3}}$ | 0.16 | 1.02 | 550 | 1.02 |
| | $\mathbf{10^{-5}}$ | 0.16 | 1.04 | 559 | 1.04 |
| | $\mathbf{10^{-7}}$ | 0.16 | 1.06 | 568 | 1.06 |

Table D10: Expanded table for reduction in bacterial population after finite doses under estimated pharyngeal PK assumptions. We calculate dose sizes necessary to achieve a 3-, 5-, and 7-$\log_{10}$ reduction in the bacterial population after 1, 3, 7, and 28 daily (24 hr) doses for ceftriaxone against *N. gonorrhoeae* using the WHO F (susceptible) and WHO X (resistant) parameter sets from Table A3.

MID landscape implied by the surveillance MIC summaries. These values help illustrate that the MIC is the main driver of higher MID values in the resistant strain compared to the susceptible strain, and other parameters such as $\psi_{\max}$, $\psi_{\min}$, and $n$ have a much smaller effect on the MID for the context of ceftriaxone against *N. gonorrhoeae*(not in general, per Appendix E.3.2).

- **Figure 4 and Tables D9 and D10**: For $N \geqslant 7$, we use the expression for $\text{MID}^{(\mu)}$ derived in Appendix D.2.3 with PK/PD parameters corresponding to the WHO F and WHO X parameter sets from Table A3. For $N < 7$, we do the same, with the following exception: we assume steady state has not yet been reached (to avoid under-estimating the required dose), so we use $A_0$ for the peak of the antibiotic concentration function $A(t)$ instead of the periodic asymptote $M$ (i.e. $A(t) = A_0 e^{-\alpha(t \bmod T)}$ instead of $A(t) = M e^{-\alpha(t \bmod T)}$). See Appendix C.1 for more discussion on this distinction in general and for the specific case of ceftriaxone. The values for Dose/MID columns are calculated with the MID values from the last column of Table D7.

### E Analysis of the MID for the Standard Growth Rate Model

In this section we explore the properties of the MID expression derived in Appendix D.2.2 for the standard growth rate model with an $E_{\max}$ dose-response curve and exponential decay PK given by Eq. (4). We begin by proving the MID is an increasing function of the dosing interval $T$ and that $\text{MID}^{(\mu)}$ converges to the MID as we increase the number of doses $N$. Then we look at the MID and $\text{MID}/T$ as functions of $T$ for parameter values corresponding to (1) five different antibiotics from Regoes et al. [40] in Section E.3.1 and (2) a range of exploratory parameters in Section E.3.2. We discuss the implications of these results here and summarize the findings in the main text.

#### E.1 Proof MID is Increasing in $T$

**Lemma 1.** *The expression in Eq. (4) for the MID is an increasing function of $T > 0$ for fixed $\psi_{\max}, E_{\max}, EC_{50}, n, \alpha > 0$ where $E_{\max} > \psi_{\max}$.*

*Proof.* The product of two positive increasing functions is increasing, and the function $x^{1/n}$ is increasing for $n > 0$. The first factor $(1 - e^{-\alpha T})$ is clearly increasing in $T$. Define

$$a(T) := e^{\frac{\psi_{\max} \alpha n T}{E_{\max}}} - 1, \quad b(T) := 1 - e^{\alpha n T \left(\frac{\psi_{\max}}{E_{\max}} - 1\right)},$$

$$F(T) := \frac{a(T)}{b(T)}.$$

Then we have

$$\frac{F'(T)}{F(T)} = \frac{a'(T)}{a(T)} - \frac{b'(T)}{b(T)}.$$

To complete the proof, we show $F(T)$ is increasing by showing $F'(T) > 0$ for $T > 0$. Since $F(T) > 0$, it suffices to show $F'(T)/F(T) > 0$ for $T > 0$. We use the same shorthand as before, and define

$$p := \frac{G \alpha n}{E}, \quad q := \alpha n \left(\frac{G}{E} - 1\right).$$

Note $p > 0$ since $G, \alpha, n, E > 0$ and $q < 0$ since $\alpha, n > 0$ but $E > G > 0$. Then we have

$$a(T) = e^{pT} - 1, \quad b(T) = 1 - e^{qT},$$

$$a'(T) = p e^{pT}, \quad b'(T) = -q e^{qT},$$

and so

$$\frac{a'(T)}{a(T)} = \frac{p}{1 - e^{-pT}}, \quad \frac{b'(T)}{b(T)} = \frac{-q}{e^{-qT} - 1}.$$

Note for $x > 0$, the identity $1 - e^{-x} < x < e^x - 1$ holds, so

$$1 - e^{-pT} < pT, \quad e^{-qT} - 1 > -qT.$$

Finally,

$$\frac{F'(T)}{F(T)} = \frac{a'(T)}{a(T)} - \frac{b'(T)}{b(T)} = \frac{p}{1 - e^{-pT}} - \frac{-q}{e^{-qT} - 1} > \frac{1}{T} - \frac{1}{T} = 0.$$

Thus $F'(T) > 0$, so $F(T)$ is increasing, so the MID expression in Eq. (4) is increasing in $T$ as claimed. $\square$

#### E.2 Proof the Dose for a Fixed Total Reduction Converges to the MID

**Lemma 2.** *For fixed $r \in (0, 1]$ where $\mu = r^{1/N}$, the expression in Eq.* (D5) *converges to the MID as $N \to \infty$ for fixed $C, \alpha, T, n, G, E$ where $E > G$.*

*Proof.* If $r = 1$, then $\mu = 1$ for all $N$, so $\text{MID}^{(\mu)} = \text{MID}$. Fix $r \in (0, 1)$, then $\mu = r^{1/N} \in (0, 1) \ \forall N \in \mathbb{N}$. The limit to be evaluated is

$$\lim_{N \to \infty} \text{MID}^{(\mu)} = \lim_{N \to \infty} C \left(1 - e^{-\alpha T}\right) \left( \frac{e^{\frac{G\alpha nT}{E}} - r^{\frac{\alpha n}{EN}}}{r^{\frac{\alpha n}{EN}} - e^{\alpha nT\left(\frac{G}{E} - 1\right)}} \right)^{1/n}.$$

Note that $C \left(1 - e^{-\alpha T}\right)$ is a positive constant; define

$$F(N) := \frac{e^{\frac{G\alpha nT}{E}} - r^{\frac{\alpha n}{EN}}}{r^{\frac{\alpha n}{EN}} - e^{\alpha nT\left(\frac{G}{E} - 1\right)}}.$$

Observe

$$\lim_{N \to \infty} r^{\frac{\alpha n}{EN}} = 1$$

and $r^{\frac{\alpha n}{EN}}$ is increasing in $N$. Additionally, since $G, \alpha, n, T, E > 0$ and $E > G$, we have

$$e^{\frac{G\alpha nT}{E}} > 1, \qquad e^{\alpha nT\left(\frac{G}{E} - 1\right)} < 1.$$

Therefore $\exists N_0$ such that $\forall N > N_0$,

$$\begin{aligned}
e^{\frac{G\alpha nT}{E}} - r^{\frac{\alpha n}{EN}} &> 0 \text{ and decreasing in } N, \\
r^{\frac{\alpha n}{EN}} - e^{\alpha nT\left(\frac{G}{E} - 1\right)} &> 0 \text{ and increasing in } N.
\end{aligned}$$

So $F(N)$ is an eventually positive and decreasing function of $N$, so $F(N)$ is also bounded. Therefore $F(N)$ converges, so we have

$$\lim_{N \to \infty} \left(F(N)\right)^{1/n} = L \in \mathbb{R}_{\geqslant 0} \quad \Longrightarrow \quad L^n = \lim_{N \to \infty} F(N).$$

Then

$$
\begin{aligned}
\lim_{N\to\infty} F(N) = \lim_{N\to\infty} \frac{e^{\frac{G\alpha nT}{E}} - r^{\frac{\alpha n}{EN}}}{r^{\frac{\alpha n}{EN}} - e^{\alpha nT\left(\frac{G}{E}-1\right)}} =& \frac{\lim\limits_{N\to\infty}\left(e^{\frac{G\alpha nT}{E}} - r^{\frac{\alpha n}{EN}}\right)}{\lim\limits_{N\to\infty}\left(r^{\frac{\alpha n}{EN}} - e^{\alpha nT\left(\frac{G}{E}-1\right)}\right)} \\
=& \frac{e^{\frac{G\alpha nT}{E}} - 1}{1 - e^{\alpha nT\left(\frac{G}{E}-1\right)}} \\
\implies & L = \left(\frac{e^{\frac{G\alpha nT}{E}} - 1}{1 - e^{\alpha nT\left(\frac{G}{E}-1\right)}}\right)^{1/n}
\end{aligned}
$$

and finally

$$
\lim_{N\to\infty} \mathrm{MID}^{(\mu)} = C\left(1 - e^{-\alpha T}\right)\left(\frac{e^{\frac{G\alpha nT}{E}} - 1}{1 - e^{\alpha nT\left(\frac{G}{E}-1\right)}}\right)^{1/n} = \mathrm{MID}
$$

as claimed. $\square$

#### E.3 Behavior of the MID and $\mathrm{MID}/T$

In this section, we explore in more detail regarding the behavior of the MID and $\mathrm{MID}/T$ as functions of the dosing interval $T$. We use both the real drug data from Table A2 and parameter explorations to illustrate the behavior of these quantities.

##### E.3.1 Behavior of $\mathrm{MID}/T$ for Regoes et al. Drugs

Figure E5 is an extended version of Figure 2 from the main text and shows the behavior of $\mathrm{MID}/T$ as a function of the dosing interval $T$ for all five drugs from Regoes et al. (ciprofloxacin, ampicillin, rifampin, streptomycin, and tetracycline). In the Regoes et al. study, the five drugs were studied against *E. coli* in vitro, limiting how detailed the precise quantitative insights we can extract are. However, we can still comment on the general trends as they pertain to the clinical use of these drugs and the implications for dosing regimens.

First, as noted in the main text, the plots for ampicillin and rifampin yield implications supported by clinical practice. Ampicillin, known to be a time-dependent beta-lactam [34, 43, 45], shows an incredibly strong increase in $\mathrm{MID}/T$ as $T$ increases, indicating that more frequent dosing (or constant dosing) is a more effective use of antibiotic exposure. In other words, at a longer dosing interval, the amount of ampicillin required to be administered each dose to eliminate the bacterial population increases substantially and unrealistically. This is consistent with empirical evidence and clinical practice where ampicillin and other beta-lactams are commonly dosed very frequently (e.g., every 4 hours [32]) or even as prolonged [45] or continuous infusions [36, 51] to maximize the time spent above MIC and thus maximize treatment success [34, 43].

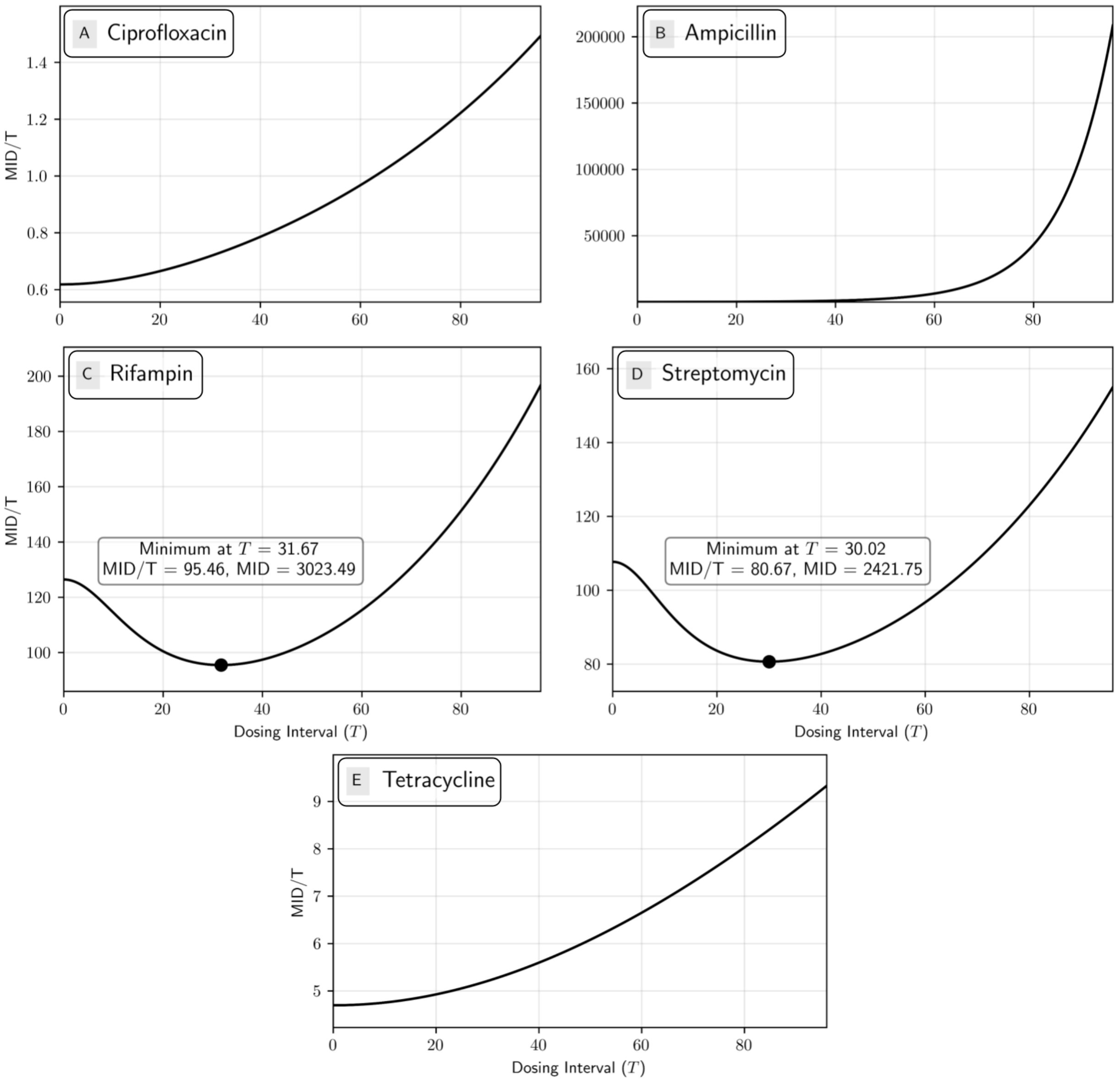

Figure E5: Plot of $\mathrm{MID}/T$ for the five drugs from Regoes et al. [40] as a function of the dose period $T$. The five drugs are ciprofloxacin, ampicillin, rifampin, streptomycin, and tetracycline. Parameter values used are given in Table A2.

Rifampin, known to be exposure- or concentration-dependent [24, 49], exhibits both a flatter curve as well as a minimum value for $\mathrm{MID}/T$ around $\approx 32$ hours and a dose size of $\approx 3$g. This minimum indicates that against *E. coli*, dosing rifampin at approximately this dose size and dosing interval is the most effective use of the overall long-term antibiotic exposure. Rifampin is usually administered once daily for tuberculosis (TB) [24, 49]. The model-derived optimum against *E. coli* is not clinically applicable, although its magnitude is comparable to doses explored in high-dose rifampin studies for TB [12].

Paralleling ampicillin, ciprofloxacin and tetracycline are both monotonically increasing in $\mathrm{MID}/T$, exhibiting no local minima. However, their respective curves are significantly less steep than ampicillin's (on the domain of Figure E5, average rates of change are: ampicillin $\sim 10^4$; ciprofloxacin and tetracycline $\sim 10^{-2}$), indicating that while more frequent dosing may potentially be more effective, one may still achieve reasonable treatment success with less frequent dosing, compared with ampicillin where the extreme steepness indicates that infrequent dosing is likely very ineffective. The resulting intervals overlap common clinical schedules, although the underlying PK/PD drivers differ among the drugs. Ciprofloxacin is typically administered 2–3 times a day [8, 28], either orally or through intermittent infusions [28, 31], and tetracycline, known to be time-dependent [7], is typically dosed orally 2–4 times a day [6].

Finally, streptomycin, a concentration-dependent aminoglycoside [30], parallels rifampin, exhibiting a local minimum around $\approx 30$ hours. This also agrees with clinical practice where streptomycin is commonly dosed infrequently, from once daily to 2–3 times a week [18, 38, 47].

As we noted with rifampin, the *in vitro* study of *E. coli* [40] limits the clinical relevance of the dose sizes themselves. In addition to this, the PK assumptions of a one-compartment model with first-order elimination is not always accurate for all drugs *in vivo* as there may be other processes such as protein binding reducing the number of unbound drug molecules, as is the case with ceftriaxone (Table A3), so precise quantitative results should be interpreted with caution, but the qualitative trends are still informative. Despite these limitations, it is encouraging that the behavior of $\mathrm{MID}/T$ for these five drugs aligns with clinical practice and empirical evidence regarding optimal dosing regimens.

##### E.3.2 Influence of Parameters on $\mathrm{MID}$ and $\mathrm{MID}/T$

The expression for the MID given by Eq. (4) depends on many parameters, each of which have varying impact on the MID and $\mathrm{MID}/T$ as functions of the dosing interval $T$. Figures E6–E9 shows the behavior of the MID and $\mathrm{MID}/T$ as functions of $T$ as we vary different parameters, using a baseline parameter set of $\psi_{\max} = 1\ \mathrm{hr}^{-1}$, $\psi_{\min} = -4\ \mathrm{hr}^{-1}$, $\mathrm{MIC} = 1$ mg/L, $n = 2.5$, and $\tau_{\mathrm{half}} = 6$ hours. We vary one parameter at a time from this baseline set to illustrate how each parameter influences the MID and $\mathrm{MID}/T$ curves.

We can observe from Figures E6–E9 several trends regarding how each parameter influences the MID and $\mathrm{MID}/T$ curves. We summarize some of these observations here and place them in context with literature.

- **Period** $T$: As proven in Appendix E.1, the MID is an increasing function of the dosing interval $T$ for fixed other parameters. This is intuitive, as less frequent

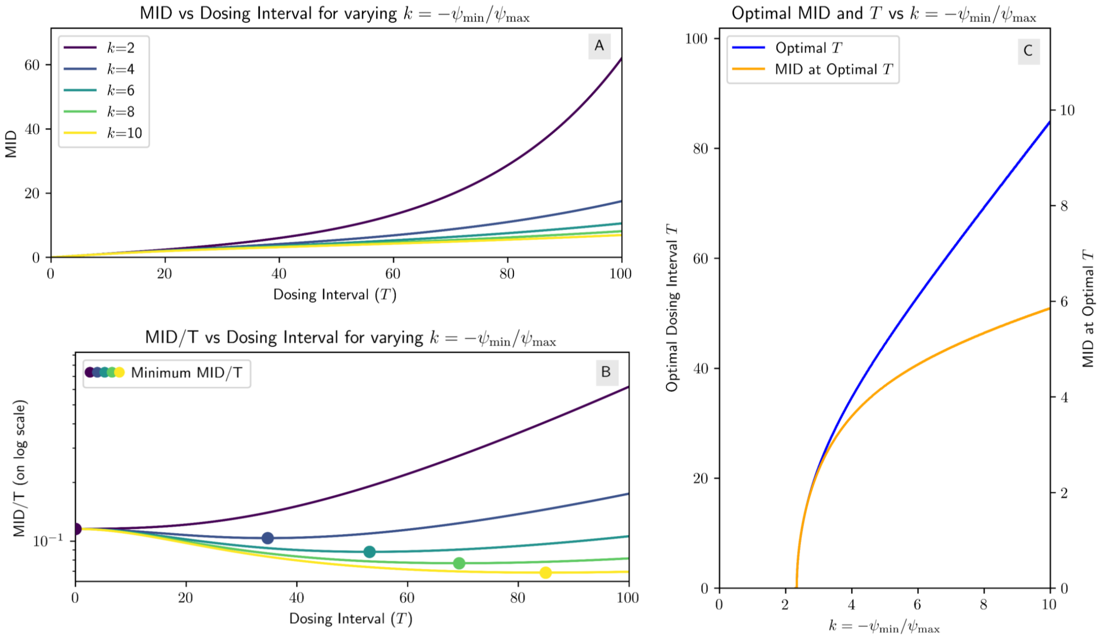

Figure E6: Behavior of the MID and MID$/T$ as functions of the dose period $T$ as $k = -\psi_{\min}/\psi_{\max}$ is varied from the baseline parameter set.

dosing means the antibiotic concentration spends more time at lower levels, allowing the bacterial population to regrow more between doses, thus requiring a larger initial dose to achieve elimination. It is already well-established that treatment period and dose fractionation can have a large impact on treatment success [4, 37]. To summarize the introduction, dosing schedules are relevant for effectively all classes of antibiotics, and the decision to dose frequently for time-dependent antibiotics or infrequently for concentration-dependent antibiotics is fundamentally a time-dependent decision.

- **MIC**: The MID is directly proportional to the MIC. Varying the MIC does not change the optimal dosing interval (i.e., the location of minima in MID$/T$ curves) but simply scales the MID and MID$/T$ curves. The key example given in the main text is the rising MICs of *N. gonorrhoeae* to ceftriaxone [14–16], which directly increase the MID and thus the required dose sizes to achieve elimination, which can be seen in practice [16].

- **Half-life** $\tau_{\text{half}}$: The half-life essentially shifts the MID graph to the right. Large values of $\tau_{\text{half}}$ correspond to slower drug elimination, which affects the duration the antibiotic concentration remains above the MIC [46].

- **Growth bounds** $k = -\psi_{\min}/\psi_{\max}$: The magnitude of this ratio can be interpreted

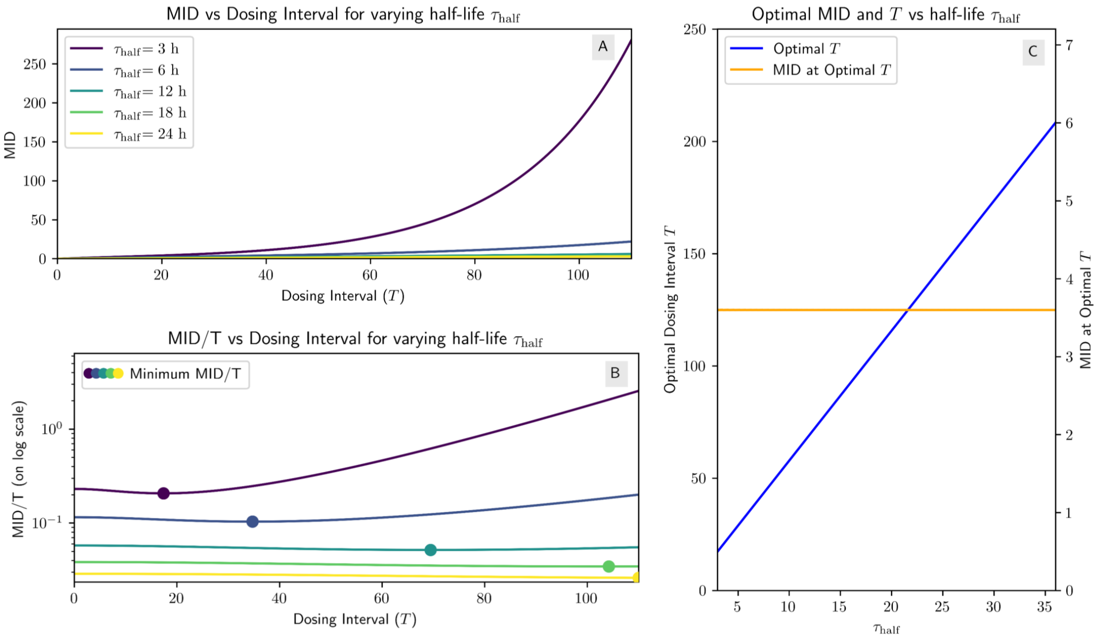

Figure E7: Behavior of the MID and MID$/T$ as functions of the dose period $T$ as the half-life $\tau_{\text{half}}$ is varied from the baseline parameter set.

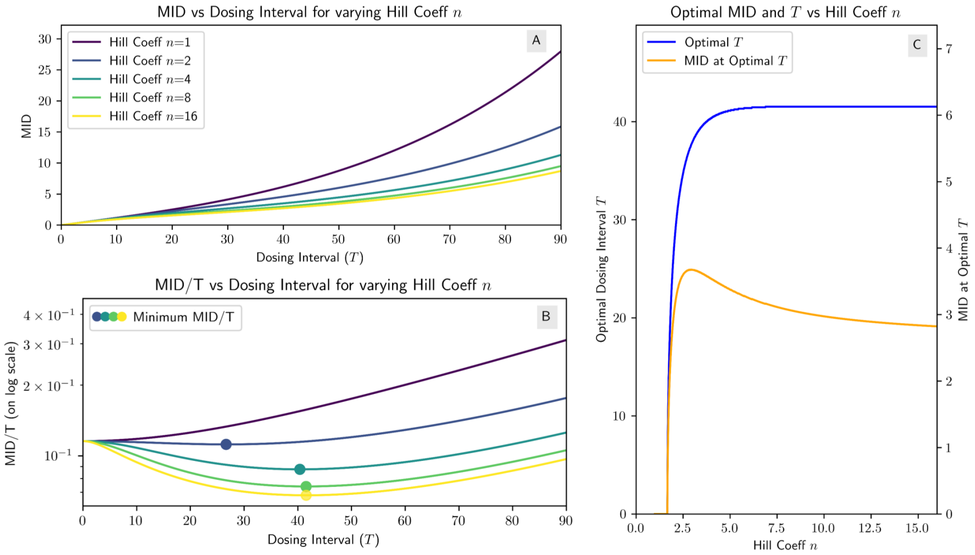

Figure E8: Behavior of the MID and MID$/T$ as functions of the dose period $T$ as the Hill coefficient $n$ is varied from the baseline parameter set.

as the overall effectiveness of the antibiotic against a particular strain. Smaller

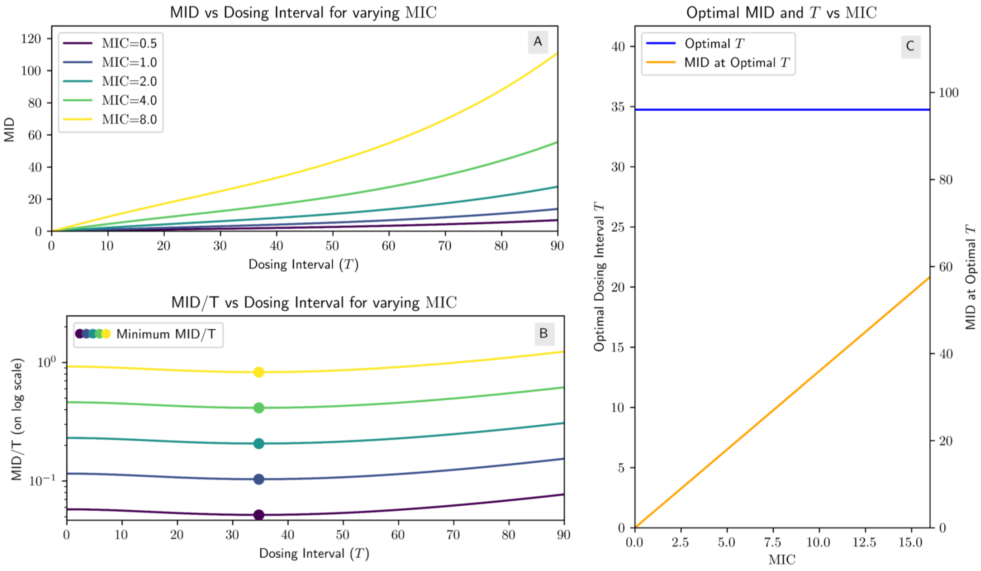

Figure E9: Behavior of the MID and MID$/T$ as functions of the dose period $T$ as the MIC is varied from the baseline parameter set.

minimum growth rates (more negative $\psi_{\min}$) and smaller maximum growth rates $\psi_{\max}$ both increase the value of $k$, and thus decrease both the MID and MID$/T$ curves (which can be seen in Figure E10 where we vary $k$ by varying $\psi_{\min}$ while holding $\psi_{\max}$ constant). Resistant strains may have higher MICs and altered values of $k$, reflecting changes in drug susceptibility as well as growth and killing dynamics [5]. However, $k$ often only varies through less than one order of magnitude in practice [20, 21, 23] whereas the MIC for a resistant strain may be 2-5 orders of magnitude larger than the MIC of a susceptible strain [14–16, 23]. Thus, while both parameters influence the MID, the increase of the MID due to increasing MIC can be much more significant in practice than the decrease due to increasing $k$ when in the context of multiple strains across a fixed bacterial species [17, 20, 23].

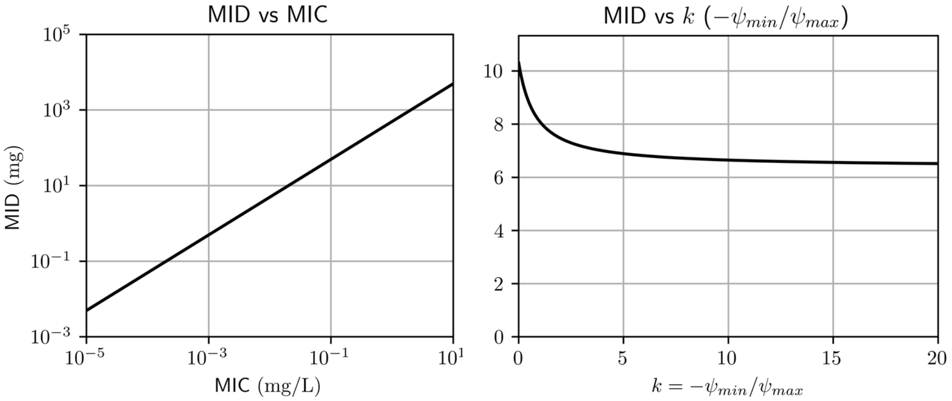

Figure E10: Behavior of the MID as a function of the MIC and $k = -\psi_{\min}/\psi_{\max}$. We use the “Illustrative midpoint” parameter set from Table A3 with varying MIC and $k$ (by varying $\psi_{\min}$ while holding $\psi_{\max}$ constant).

### F Comparison with Independent Hollow-Fibre Infection Model Outcomes

To examine whether the strain- and site-specific MID estimates were broadly consistent with independent dynamic-exposure data, we compared them with a published 7-day hollow-fibre infection model (HFIM) that simulated human concentration–time profiles following single intramuscular ceftriaxone doses. The HFIM examined WHO F, WHO R, WHO Z, and WHO X; we restricted this comparison to WHO F and WHO X because complete ceftriaxone pharmacodynamic parameterizations were available for these two strains. The HFIM simulated 125–1000 mg under human plasma pharmacokinetics for WHO F, 500 and 1000 mg under human plasma pharmacokinetics for WHO X, and 500 and 1000 mg under estimated oropharyngeal pharmacokinetics for WHO X [48].

In WHO F, all tested doses were more than 2,000-fold above the urogenital MID (0.06 mg), and all reduced bacterial counts below the detection limit, with no regrowth detected through day 7. For WHO X under plasma pharmacokinetics, 500 mg (dose/MID = 2.33) caused rapid initial suppression but regrowth occurred by 48 h, whereas 1000 mg (dose/MID = 4.65) reduced bacterial counts below the detection limit, with no regrowth detected through day 7. The 500 mg dose was just above the modeled single-dose requirement for a 3-$\log_{10}$ reduction (474 mg) and below the 5-$\log_{10}$ requirement (800 mg); 1000 mg was above the 5-$\log_{10}$ requirement and below the 7-$\log_{10}$ requirement (1911 mg). Under estimated oropharyngeal pharmacokinetics, 500 mg was below the pharyngeal MID (dose/MID = 0.93), and bacterial density increased during the first 7.5 h. A 1000 mg dose exceeded the MID (dose/MID = 1.86) and produced initial killing, but was below the modeled single-dose requirement for a 3-$\log_{10}$ reduction (1185 mg) and was followed by regrowth.

Because the within-condition killing curves overlapped substantially for several doses and several observations reached the detection limit, these data do not support a robust quantitative correlation between dose/MID and log decline. We therefore interpret the HFIM as a qualitative external consistency check. The observed ordering was broadly consistent with the MID-based prediction of treatment difficulty: WHO F under plasma exposure was readily reduced below the detection limit, with no regrowth detected through day 7, WHO X under plasma exposure required higher exposure, and WHO X under oropharyngeal exposure was least responsive. This comparison is not a direct validation of the periodic steady-state MID threshold because the HFIM simulated a single intramuscular dose with an absorption phase; nevertheless, the half-life, free-fraction, and oropharyngeal-penetration assumptions were close to those used in the MID calculations. It supports the main idea of the framework that both pharmacodynamics (net growth depending on concentration) and pharmacokinetics (e.g. half-life) need to be taken into consideration.

One caveat concerns the pharmacodynamic inputs: the HFIM study reports ceftriaxone Etest-determined ceftriaxone MICs of $< 0.002$ mg/L for WHO F and 2 mg/L for WHO X and microbroth dilution MICs of 0.004 mg/L for WHO F and 1 mg/L for WHO X, whereas the zMIC values used here (Table A3) are 0.00012 mg/L and 0.42 mg/L. Because the MID scales directly with the assumed MIC, this comparison should be read as a check on the ordering of treatment difficulty rather than on absolute dose levels.

### G Binary-PD Approximation Drawbacks

Given the emphasis on the importance of many complicating parameters in the MID expression, one may wonder if there are any simplifying assumptions which can be made to make the MID easier to calculate or understand. Similar to how we approximated PK as a step function to show our framework, we can also approximate PD (dose-response curve $R(A)$) as a step function where concentrations sub-MIC are treated as if there is no antibiotic present and concentrations above the MIC are treated as if the maximum effect of the antibiotic is achieved. In other words, we define

$$R_B(A) = \begin{cases} \psi_{\text{max}} & \text{if } A < \text{MIC} \\ \psi_{\text{min}} & \text{if } A \geqslant \text{MIC}. \end{cases}$$

Note we will use the subscript $B$ to denote the binary-PD approximation. The dose-response “curve” defined by $R_B$ neglects all intermediate antibiotic effects between no antibiotic and maximum effect, and does not take steepness of the response into account. The dose-response curve defined by $R_B$ is shown in Figure G11 next to a Hill dose-response curve for contrast. The case against the binary-PD approximation and MIC-only analysis has already been made in literature [10, 34, 40], however, it does allow for a much simpler expression for the MID, which we will now derive and explore for the sake of comparison to the full MID expression.

| **Strain** | **HFIM PK** | **Dose (mg)** | **MID (mg)** | **Dose/ MID** | **Position relative to one-dose model** | **Observed HFIM outcome** |
|---|---|---|---|---|---|---|
| **WHO F** | Plasma | 125 | 0.06 | $\approx$2,083 | Far above modeled 7-$\log_{10}$ threshold (0.27 mg) | Below detection limit by 7.5 h; no regrowth through day 7 |
| | Plasma | 250 | 0.06 | $\approx$4,167 | Far above modeled 7-$\log_{10}$ threshold (0.27 mg) | Below detection limit by 7.5 h; no regrowth through day 7 |
| | Plasma | 500 | 0.06 | $\approx$8,333 | Far above modeled 7-$\log_{10}$ threshold (0.27 mg) | Below detection limit by 7.5 h; no regrowth through day 7 |
| | Plasma | 1000 | 0.06 | $\approx$16,667 | Far above modeled 7-$\log_{10}$ threshold (0.27 mg) | Below detection limit by 7.5 h; no regrowth through day 7 |
| **WHO X** | Plasma | 500 | 215 | 2.33 | Above 3-$\log_{10}$ threshold (474 mg); below 5-$\log_{10}$ threshold (800 mg) | Rapid initial killing; undetectable at 24 h; regrowth to $4.6 \times 10^8$ CFU/mL at 48 h |
| | Plasma | 1000 | 215 | 4.65 | Above 5-$\log_{10}$ threshold (800 mg); below 7-$\log_{10}$ threshold (1911 mg) | Rapid killing; below detection limit; no regrowth through day 7 |
| | Orophx. | 500 | 537 | 0.93 | Below MID | No substantial killing; $9.9 \times 10^4$ to $2.6 \times 10^6$ CFU/mL at 7.5 h |
| | Orophx. | 1000 | 537 | 1.86 | Above MID; below 3-$\log_{10}$ threshold (1185 mg) | Initial killing then regrowth ($\sim 10^6$ CFU/mL at 24 h; $\sim 10^{11}$ CFU/mL at 48 h) |

Table F11: Qualitative comparison of MID-based expectations with outcomes in an independent ceftriaxone HFIM. HFIM outcomes are from [48]. MID values and modeled single-dose reduction thresholds are calculated as described in Appendix A.1.1. Because several within-condition killing curves overlapped and several observations reached the detection limit, this comparison is qualitative and is not a direct validation of the MID threshold.

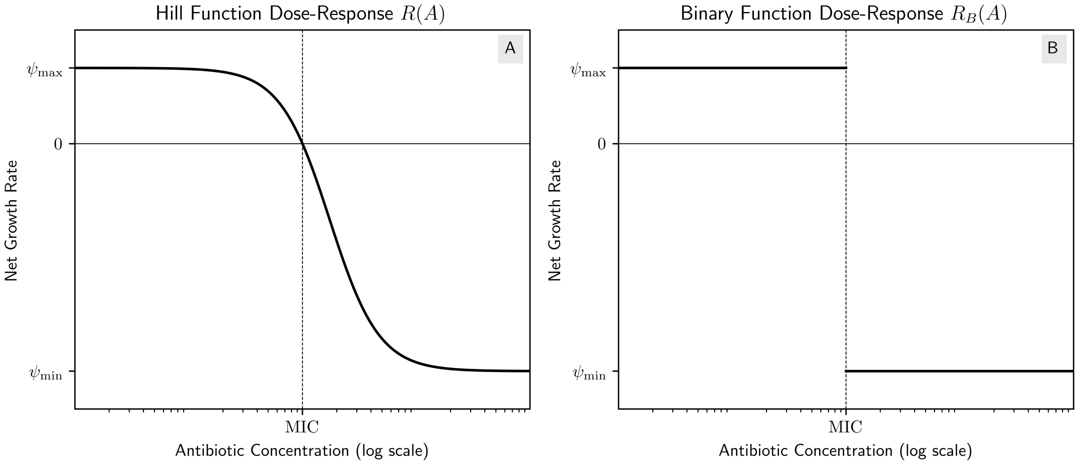

Figure G11: Illustration of the dose-response curve under the binary-PD approximation $R_B$ compared to a Hill dose-response curve.

Define $f$ to be the fraction of the dosing interval $T$ where $A(t) \geqslant \text{MIC}$ (i.e. $f = \frac{\%T_{>\text{MIC}}}{100}$). Then the average net growth rate over one period is

$$(1 - f)\psi_{\max} + f\psi_{\min}.$$

To achieve zero net growth, we set

$$\begin{aligned} 0 &= (1 - f^*)\psi_{\max} + f^*\psi_{\min} \\ \implies f^* &= \frac{\psi_{\max}}{\psi_{\max} - \psi_{\min}}. \end{aligned}$$

If we define $k = -\psi_{\min}/\psi_{\max}$, then we can write

$$f^* = \frac{1}{1 + k}$$

as the critical fraction of time above the MIC needed to achieve periodicity under the binary-PD approximation; if the fraction of time above the MIC is greater than $f^*$, then the bacterial population will decrease globally, and if it is less than $f^*$, then the bacterial population will increase globally. To derive the MID under this approximation, we need to find the value of $A_0$ such that the fraction of time above the MIC is equal to $f^*$. Using the antibiotic concentration function $A(t)$ given in Eq. (3), we know that if we dose $A_0$, then the steady state peak of each period is $M = \frac{A_0}{1 - e^{-\alpha T}}$. Define $C$ such that

$$M = C \cdot \text{MIC}$$

so it takes $\log_2(C)$ half-lives ($\tau_{\text{half}}$) for the antibiotic concentration to decay from $M$ to the MIC. We then have three cases:

(i) If $C < 1$, then the antibiotic concentration is always below the MIC and $f = 0$.

(ii) If $C > 1$ but $\log_2(C)\tau_{\text{half}} \geqslant T$, then the antibiotic concentration is above the MIC for the entire period and $f = 1$.

(iii) If $C > 1$ but $\log_2(C)\tau_{\text{half}} < T$, then the antibiotic concentration is above the MIC for only part of the period and $0 < f < 1$.

Case (iii) is the only case which yields a nontrivial MID, so we focus on that case; we need to find the value of $C$ which yields $f = f^*$. In other words, we must solve

$$\frac{\log_2(C)\tau_{\text{half}}}{T} = \frac{1}{1+k}$$

for $C$. This gives

$$C = e^{\frac{\alpha T}{k+1}}.$$

Recalling that

$$C = \frac{M}{\text{MIC}} = \frac{A_0}{(1 - e^{-\alpha T})\,\text{MIC}},$$

we find the MID under the binary-PD approximation is given by

$$\text{MID}_B = \text{MIC}\left(1 - e^{-\alpha T}\right) e^{\frac{\alpha T}{k+1}}. \tag{G6}$$

This expression is similar to but much simpler than the full expression for the MID, which was

$$\text{MID} = \text{MIC}\left(1 - e^{-\alpha T}\right)\left(k\frac{e^{\frac{\alpha n T}{k+1}} - 1}{1 - e^{\frac{-k\alpha n T}{k+1}}}\right)^{1/n}.$$

Since the $\text{MID}_B$ expression is much simpler, one may wonder if it is a sufficient approximation of the MID. First, note that $\text{MID}_B$ is the limit of the MID as $n \to \infty$ with MIC, $\psi_{\max}$, and $\psi_{\min}$ held fixed (so $EC_{50} = \text{MIC}\ k^{1/n} \to \text{MIC}$ varies; Appendix B), so for larger Hill coefficients, the binary-PD approximation should be more accurate than for smaller Hill coefficients. However, for realistic dose-response curves, the Hill coefficient is still quite moderate (e.g. $n =$0.5–4 for many antibiotics [20, 40]), so the binary-PD approximation remains inaccurate; we illustrate this using tetracycline and rifampin, with Hill coefficients $n = 0.61$ and $n = 2.5$ respectively, the smallest and largest Hill coefficients from the data in [40]. In Figure G12, we plot the MID and $\text{MID}_B$ as functions of $T$ for both drugs, and we see that the binary-PD approximation is not accurate for either drug, although it is more accurate for the drug with the larger Hill coefficient. Notably, for tetracycline, $\text{MID}_B$ underestimates the MID by almost an order of magnitude and is additionally the wrong concavity (shape).

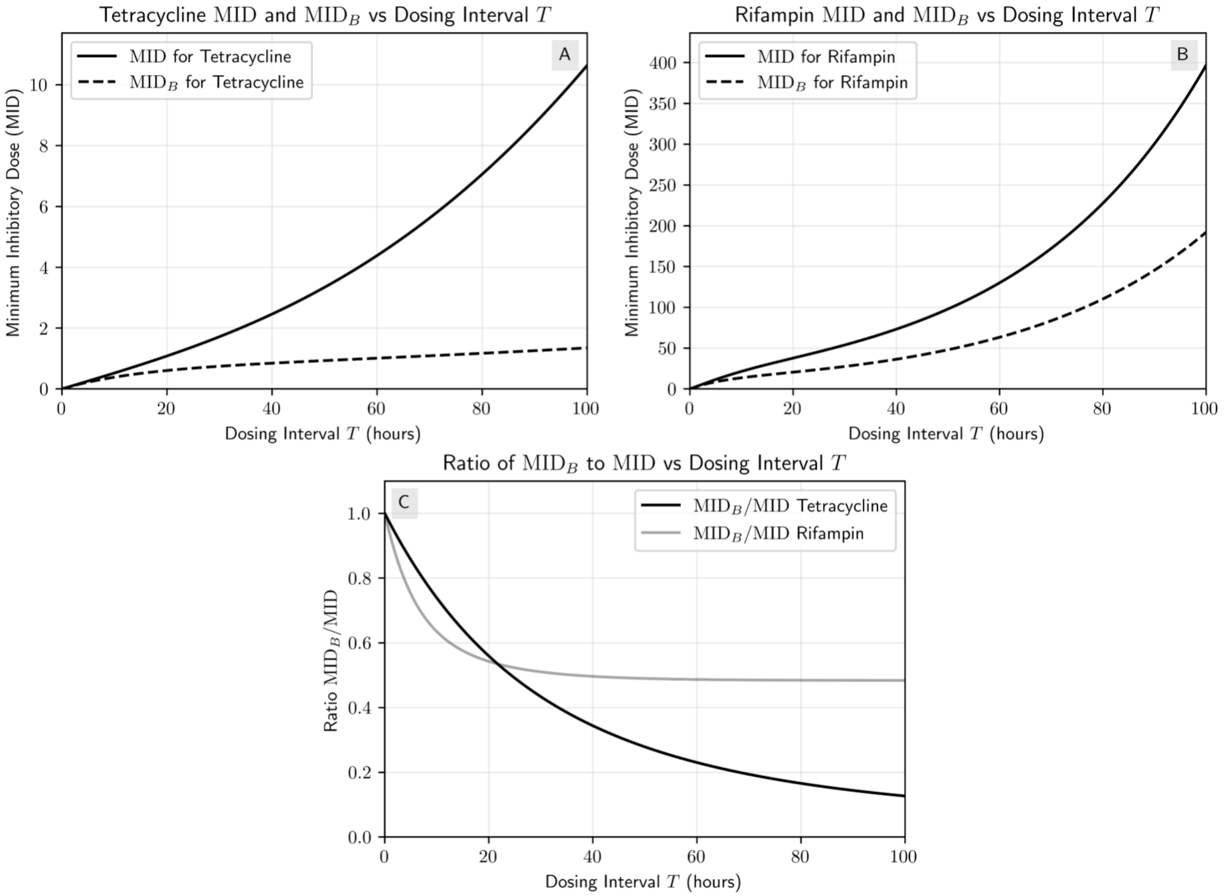

Figure G12: Comparison of MID and $\text{MID}_B$ for tetracycline and rifampin. (A) MID (solid line) and $\text{MID}_B$ (dashed line) as functions of $T$ for tetracycline with Hill coefficient $n = 0.61$. (B) MID (solid line) and $\text{MID}_B$ (dashed line) as functions of $T$ for rifampin with Hill coefficient $n = 2.5$. (C) Ratio $\frac{\text{MID}_B}{\text{MID}}$ as a function of $T$ for both drugs.

The next natural question to ask is how to quantify the error in case there is a simple correction factor that can be applied. To this end, we calculate the ratio $\frac{\text{MID}_B}{\text{MID}}$ as

$$\mathcal{R} := \frac{\text{MID}_B}{\text{MID}} = \left( \frac{1}{k} \cdot \frac{1 - e^{\frac{-k\alpha n T}{k+1}}}{1 - e^{\frac{-\alpha n T}{k+1}}} \right)^{1/n} \tag{G7}$$

and plot it as a function of $T$ for both drugs in Figure G12C. We see that the ratio is not constant or even linear, so there is no simple correction factor that can be applied to $\text{MID}_B$ to get the MID.

Through some algebra, the ratio $\mathcal{R}$ also shows

(i) When $|\psi_{\min}| > \psi_{\max}$, $\text{MID}_B$ underestimates the MID.

(ii) When $|\psi_{\min}| < \psi_{\max}$, $\text{MID}_B$ overestimates the MID.

(iii) When $|\psi_{\min}| = \psi_{\max}$, $\text{MID}_B$ equals the MID.

This is particularly problematic for the drugs where $|\psi_{\min}| > \psi_{\max}$, as in those cases, the binary-PD approximation is overly optimistic regarding outcome (i.e. it suggests dose sizes that are likely smaller than necessary to achieve elimination). Many antibiotics, especially those that are bactericidal, satisfy $|\psi_{\min}| > \psi_{\max}$ [40], so this is a common scenario in practice.

We conclude that the binary-PD approximation is not sufficient to accurately calculate the MID for realistic dose-response curves.

[20] Sunniva Foerster, Daniel Golparian, Susanne Jacobsson, Lucy J Hathaway, Nicola Low, William M Shafer, Christian L Althaus, and Magnus Unemo. Genetic resistance determinants, in vitro time-kill curve analysis and pharmacodynamic functions for the novel topoisomerase II inhibitor ETX0914 (AZD0914) in *Neisseria gonorrhoeae*. *Frontiers in Microbiology*, 6, 2015.

[21] Sunniva Foerster, Magnus Unemo, Lucy J Hathaway, Nicola Low, and Christian L Althaus. Time-kill curve analysis and pharmacodynamic modelling for in vitro evaluation of antimicrobials against *Neisseria gonorrhoeae*. *BMC Microbiology*, 16(1), 2016.

[22] Denis Garot, Renaud Respaud, Philippe Lanotte, Nicolas Simon, Emmanuelle Mercier, Stephan Ehrmann, Dominique Perrotin, Pierre-François Dequin, and Chantal Le Guellec. Population pharmacokinetics of ceftriaxone in critically ill septic patients: a reappraisal. *British Journal of Clinical Pharmacology*, 72(5):758–767, 2011.

[23] Urša Gubenšek, Myrthe de Laat, Sunniva Foerster, Anders Boyd, and Alje Pieter van Dam. Pharmacodynamics of ceftriaxone, ertapenem, fosfomycin and gentamicin in *Neisseria gonorrhoeae*. *Antibiotics*, 11(3):299, 2022.

[24] Tawanda Gumbo, Arnold Louie, Mark R Deziel, Weiguo Liu, Linda M Parsons, Max Salfinger, and George L Drusano. Concentration-dependent Mycobacterium tuberculosis killing and prevention of resistance by rifampin. *Antimicrobial Agents and Chemotherapy*, 51(11):3781–3788, 2007.

[25] J.K. Hale. *Ordinary Differential Equations*. Dover Books on Mathematics Series. Dover Publications, 2009.

[32] Emily G. McDonald, Gloria Aggrey, Abdullah Tarık Aslan, Michael Casias, Nicolas Cortes-Penfield, Mei Qin Denise Dong, Susan Egbert, Brent Footer, Burcu Isler, Madeline King, Mira Maximos, Terence C. Wuerz, Ahmed Abdul Azim, Jhongert Alza-Arcila, Anthony D. Bai, Michelle Blyth, Tom Boyles, Juan Caceres, Devin Clark, Kusha Davar, Justin T. Denholm, Graeme Forrest, Bassam Ghanem, Stefan Hagel, Alexandra Hanretty, Fergus Hamilton, Philipp Jent, Minji Kang, Geena Kludjian, Tim Lahey, Jonathan Lapin, Rachael Lee, Timothy Li, Dhara Mehta, Jessica Moore, Clayton Mowrer, Georges Ouellet, Rebecca Reece, Jonathan H. Ryder, Alexandre Sanctuaire, James M. Sanders, Bobbi Jo Stoner, Jessica M. So, Jean-François Tessier, Raghavendra Tirupathi, Steven Y. C. Tong, Noah Wald-Dickler, Arsheena Yassin, Christina Yen, Brad Spellberg, and Todd C. Lee. Guidelines for diagnosis and management of infective endocarditis in adults: a WikiGuidelines group consensus statement. *JAMA Network Open*, 6(7), 2023.

[33] Pierre Montagnier, Christopher C Paige, and Raymond J Spiteri. Real Floquet factors of linear time-periodic systems. *Systems & Control Letters*, 50(4):251–262, 2003.

[34] Markus Mueller, Amparo de la Peña, and Hartmut Derendorf. Issues in pharmacokinetics and pharmacodynamics of anti-infective agents: kill curves versus MIC. *Antimicrobial Agents and Chemotherapy*, 48(2):369–377, 2004.

[35] National Center for Biotechnology Information. PubChem compound summary for tetracycline. https://pubchem.ncbi.nlm.nih.gov/compound/Tetracycline, 2004.

Bethesda (MD): National Library of Medicine (US), National Center for Biotechnology Information.

[45] Alwin Tilanus and George Drusano. Optimizing the use of beta-lactam antibiotics in clinical practice: a test of time. *Open Forum Infectious Diseases*, 10:ofad305, 2023.
